# Reasoning under ambiguity in transitive inference with meta-learned plastic networks

**DOI:** 10.64898/2026.11.27.769823

**Authors:** Vahagn Grigoryan, Samuel F. Feng

## Abstract

Transitive inference (TI) is usually studied with items that the learner can always identify. We ask what a network that learns orderings from experience does when it cannot tell two items apart. We use the meta-learned plastic recurrent network of Miconi and Kay (MK), which learns a new ordering within an episode through neuromodulated Hebbian plasticity, and replace its random item codes with a structured code in which any two items can be made exactly indistinguishable. MK’s network, which never saw ambiguity during meta-training, stays accurate when the ambiguity leaves the answer determined (96.64%). Where the answer is undetermined, any agent scores 50% on average by construction, and the network does too (49.78%), which checks the task rather than the network. When two items are merged during learning, accuracy on the pairs whose answer is still determined stays high. Networks can be meta-trained even when every shown item is ambiguous (*κ* = 1), and reaching 60% accuracy takes more episodes than at *κ* = 0 or 0.5. At *κ* = 1, five networks meta-trained until they were significantly above 60% reach 59.52 *±* 0.32% (mean *±* s.e.), below MK’s network (63.16%), a Bayesian agent that does not use adjacency (64.51%), and a 75% ceiling. Networks meta-trained without ambiguity under our shorter budgets are also below MK’s network, so this gap may reflect training budget rather than ambiguity. In MK’s network, the mean readout of an ambiguous item is close to a sum of one value per item, *f* (*X*) + *f* (*Z*) (*R*^2^ = 0.998), as expected from the averaging code. If the two input slots are compared by subtraction, which we infer but did not measure, comparing such sums reaches the ceiling whenever *f* is correctly ordered. In a preliminary test without a no-link control, the network answers comparisons between two lists joined only through an ambiguous item correctly in 84% of trials pooled over the nine cross-list pairs, with pair accuracies from above 90% down to near 60%.

## 1 Introduction

Reasoning often requires combining pairwise facts into an order that was never observed directly. Suppose every student at school A is taller than every student at school B, and every student at B is taller than every student at C. Without ever comparing A with C, we can conclude that any student from A is taller than any student from C. This is transitive inference (TI): from *A > B* and *B > C*, infer *A > C* (Bryant and Trabasso, 1971). Children (Bryant and Trabasso, 1971), rats (Dusek and Eichenbaum, 1997) and monkeys (Treichler and Van Tilburg, 1996) all solve versions of this task. Accuracy typically rises with the distance between two items in the order (the symbolic distance effect), and items at the ends of the list are chosen correctly most often (the terminal item effect) (Jensen et al., 2015). Monkeys have also been tested on list linking, where two separately learned lists must be joined into one order (Treichler and Van Tilburg, 1996).

Several accounts explain how such an order is built. In hippocampal accounts, overlapping episodes are integrated, either during learning or when memories are retrieved (Frank et al., 2003; Kumaran and McClelland, 2012; Zeithamova et al., 2012). A related view holds that the brain builds a map of relational structure, in which items are placed by their relations to one another (Garvert et al., 2017; Behrens et al., 2018; Whittington et al., 2020). Trained neural networks and theory have added mechanistic accounts: the dynamics and geometry of recurrent networks trained on TI (Kay et al., 2024), a mathematical theory of relational generalization in TI (Lippl et al., 2024), and the assembly of separately learned knowledge in humans and networks (Nelli et al., 2023). Models based on value updating explain TI behaviour as well (Jensen et al., 2015; Ciranka et al., 2022).

Meta-learning offers another route to mechanisms. Instead of fixing a learning rule, one optimizes a network across many tasks so that it learns each new task quickly, and then asks what it has learned to do. Networks with fast weights (Schmidhuber, 1992) and with differentiable, neuromodulated Hebbian plasticity (Miconi et al., 2018, 2020) can be meta-trained in this way, and meta-reinforcement learning has been proposed as a model of prefrontal function (Wang et al., 2018). Other approaches meta-learn the starting point of a gradient-based inner loop (Finn et al., 2017), or a neuromodulatory network that gates such learning for continual learning (Beaulieu et al., 2020). In plastic networks, by contrast, the within-task learning runs through the network’s own Hebbian updates. Three-factor rules of this kind, where a modulatory signal gates Hebbian change, have experimental support (Gerstner et al., 2018), and neuromodulators have long been linked to the regulation of learning itself (Doya, 2002).

Miconi and Kay (2025) (MK below) meta-trained such a plastic network on TI. In each episode the network sees a new set of arbitrary items and learns their order from adjacent pairs alone, through Hebbian plasticity gated by a self-generated neuromodulatory signal. It then performs TI on all pairs, shows the symbolic distance and end-item effects, and links separately learned lists after a few trials with the linking pair. MK also describe its mechanism: each item acquires, within the episode, a representation whose projection onto the readout grows with its rank. Some meta-training runs end instead in a lower-performing “passive” solution that cannot link lists.

These models, like the experiments they explain, give every item a code that identifies it. Real learners often cannot tell which item they are facing. Return to the schools, and suppose you meet a student who is from B or from C, but you cannot tell which. Is this student shorter than a student from A? Yes, whichever school the student comes from; the ambiguity does not block the answer. Is the student taller than a student from C? If the student is from B, yes; if from C, the order gives no answer. Here the ambiguity blocks the inference, and the best one can do is guess. An ideal reasoner answers in the first case and guesses in the second. In reinforcement learning, inputs that do not identify the underlying state are known as perceptual aliasing (Whitehead and Ballard, 1991), and partially observable decision processes formalize how to act on them (Kaelbling et al., 1998). A Bayesian observer handles such uncertainty by keeping a distribution over the hidden state (Ma et al., 2006; Pouget et al., 2013; Tenenbaum et al., 2011). Probabilistic models of TI exist (Jensen et al., 2015; Mannella and Pezzulo, 2024), but they too assume that each item is identified. To our knowledge, no model of TI has been tested on items that are ambiguous by construction.

Here we build a structured input code in which any two items can be made exactly indistinguishable, and we use it to ask three questions of MK’s network and of networks meta-trained with ambiguity. First, does the network stay accurate when the ambiguity leaves the answer determined? We test MK’s network, which never saw ambiguity, on blocking and non-blocking test trials, and on episodes in which two items are merged during learning. On the trials whose answer is undetermined, any agent scores 50% on average, so these trials check the task, not the network. Second, can the network be meta-trained when ambiguity is frequent, up to the case where no item is ever seen unambiguously, and how does ambiguity affect meta-training? We compare the trained networks with a ceiling and a Bayesian agent. Third, how does the network represent ambiguous items, and can it chain inferences through one? We find that the mean readout of an ambiguous item in MK’s network is close to a sum of one learned value per item, as the averaging code leads one to expect, and that comparing such sums reaches the ceiling once the values are ordered. In a preliminary test, the network answers many comparisons across two lists joined only through an ambiguous item correctly.

## 2 Methods

All experiments are modifications of MK’s public code (Miconi and Kay, 2025),^1^ downloaded on 25 June 2026 together with their saved parameters of the active network. Our modified scripts are Python notebooks using PyTorch, run on Google Colab (see Code and data availability).

### 2.1 Task

Each episode uses a fresh set of items with a hidden ordering. An episode has 30 trials. In each trial two items are shown together, one in each of two input slots, the network chooses one of them, and it receives a reward of +1 or *−*1 depending on whether it chose the higher-ranked item. The first 20 trials (training trials) use only adjacent pairs; the last 10 (test trials) use all pairs, and performance is measured on these. A trial has four time steps: stimulus (step 1), response (step 2), reward (step 3) and delay (step 4). We follow MK’s convention: *A* is the highest-ranked item and *H* the lowest, and “choose item 1” is correct when item 1 ranks higher. During meta-training the number of items varies across episodes. It is drawn uniformly from {4, 5, 6, 7, 8} once per block of three consecutive meta-training episodes and shared by all agents of the batch (random.choice(range(4,9)) in MK’s code, unchanged in ours). MK’s text says four to nine items, but their code gives four to eight. With the structured code (Section 2.3), the *n* items of an episode are the first *n* columns of the shuffled matrix *C*. Unless stated otherwise, evaluations use 8 items, 20 training trials and 10 test trials; the linking experiments differ (Section 2.4).

### 2.2 Network and meta-training

The network is MK’s recurrent network of 200 units. Its recurrent weights are the sum of fixed weights and a plastic component, *W*_rec_ + *A ⊙ P* (*t*). The plastic weights *P* (*t*) start at zero in each evaluation episode (for meta-training and the linking experiments, see below) and change through a Hebbian eligibility trace *H*(*t*) gated by a neuromodulatory signal *m*(*t*) that the network produces itself. Neural activity and eligibility traces are reset at the start of each trial, so the plastic weights are the only memory across trials. All other parameters are optimized between episodes with the advantage actor-critic algorithm (A2C) (Mnih et al., 2016), so the within-episode learning rule is discovered by meta-training.

As implemented in MK’s code, unchanged in ours, with *r*(*t*) *∈* R^200^ the activity and *u*(*t*) the input at step *t*:

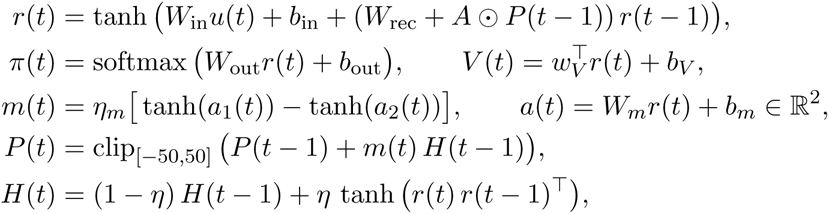

with tanh applied elementwise to the outer product. *A* is a full 200 *×* 200 matrix and *η*, *η_m_* are scalars, all optimized between episodes (initial values *U* (*−*0.01, 0.01), 0.7 and 1; in MK’s network *η* = 1.19 and *η_m_* = 1.62). Two steps of zero input precede the first trial of an episode. The input *u*(*t*) *∈* R^37^ holds the two 15-bit items (stimulus step only), a go bit (response step only), a constant bias, the elapsed fraction of the episode, the reward of the previous step (*±*1 at the reward step, 0 otherwise), one input that is always 0, and a one-hot copy of the action chosen at the response step (reward step only). An action is sampled from *π*(*t*) at every step, but only the sample at the response step is the agent’s choice and is rewarded; action 1 means “choose item 1”.

Our meta-training runs use MK’s settings: batches of 32 agents and Adam (Kingma and Ba, 2014) with learning rate 10*^−^*^4^, for a fixed budget of 50 000 episodes unless stated otherwise. All other settings are also MK’s, unchanged in all our runs. Returns are discounted with *γ* = 0.9 over the 120 steps of an episode, and the advantage is the return minus *V* (*t*). The policy-gradient term sums over all 120 steps, not only the response steps, with weight 3 on the test-trial steps. The value loss (squared advantage) has weight 0.1. Instead of an entropy bonus, MK’s code penalizes the sum of squared action probabilities at every step, with weight 0.1. These terms are averaged over the batch and divided by the episode length, and a penalty 10*^−^*^4^ *P̅*^2̅^ on the plastic weights at the end of the episode is added; penalties on *m*(*t*), on activity and on the weights (L2) are zero. Gradients are clipped to a global norm of 2, Adam uses *ɛ* = 10*^−^*^6^, and the parameters are not updated during the first 101 episodes. During meta-training only, *P*, *r* and *H* are reset every three episodes rather than every episode: the three episodes of a block (new items each time, same number of items) share the plastic weights, with gradients truncated between episodes, and in the test trials of the second and third episode each trial uses, with probability 0.25, the items of an earlier episode of the block. Evaluations reset *P* every episode, except in the linking experiments (Section 2.4), where *P* is kept across three consecutive episodes.

For every evaluation of a pretrained agent we used MK’s original pretrained network, which was meta-trained without any ambiguity. This is MK’s higher-performing, “active” network, the one that can link lists; we call it “MK’s network” throughout.

#### Repeated meta-training

To check whether our meta-training results are typical, we repeated meta-training with five seeds (1 to 5) in four conditions: *κ* = 0, *κ* = 0.5 and *κ* = 1 (Section 2.4), and uncertain learning. The seed fixes the initial weights and all random draws of a run, and seed *s* starts from the same initial weights in all four conditions. At *κ* = 1 every run was stopped by the Wilcoxon rule of Section 2.5 at *T*_0.6_. The other runs were meta-trained for 20 000 episodes, and *T*_0.5_ and *T*_0.6_ were recorded with the same test without stopping. The repeated runs therefore had a smaller budget than the single networks trained with the fixed budget of 50 000 episodes; we return to this confound in the Results and Discussion.

### 2.3 A structured code for ambiguous items

In MK’s task the items are random binary vectors of length 15. With such codes there is no clean way to make two items look alike. We therefore built a 15 *×* 8 matrix *C* with entries *±*1 and use its columns as the 8 items. Let

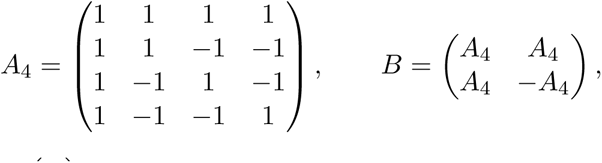

and let *C* be the matrix 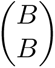 with its first row removed. Any two columns of *C* agree in exactly 7 positions and differ in the other 8. The 28 pairs of columns share these sets of 7 positions four at a time: there are 7 such sets, and each is shared by four pairs with no column in common. To keep the code random from episode to episode, we multiply random rows by *−*1 and shuffle the rows and the columns.

To make item *X* indistinguishable from item *Z*, we set to zero the 8 positions in which they differ, and write the result as *X/Z*. The values at the 7 remaining positions identify the pair {*X, Z*} but not which of the two items is meant. The operation is symmetric (*X/Z* and *Z/X* are the same input), and different pairs give different inputs: Left/Right pairs that keep the same 7 nonzero positions differ in the signs at those positions, so all 28 ambiguous inputs are distinct. For two items *x, z ∈* {*−*1, 1}^15^, the ambiguous stimulus is exactly their average (*x* + *z*)*/*2: where the items agree it equals *x*, and where they differ *x* = *−z*, so it equals 0. This property is used in Section 3.6.

As a check, we ran MK’s network on this code without zeroing anything. Accuracy was around 93%, compared with 91.54% on MK’s random items.

### 2.4 Ambiguity conditions

#### Blocking and non-blocking test trials

Training trials are unchanged (structured code, no ambiguity), and ambiguity appears only in test trials. In each test trial we draw three different items *x*, *y*, *z*. The agent is asked to compare *x* with *y*, but one of the two is replaced by its ambiguous version with *z*. In the *non-blocking* condition, the item merged with *z* is chosen so that *z* lies on the same side of the other item. For example, if the agent compares *B* with *F* and *B* is shown as *B/C*, both *B* and *C* rank above *F*, so the answer is still determined. In the *blocking* condition, *z* is required to be the highest or the lowest of the three items, and the item merged with *z* is the one for which *z* lies on the opposite side of the other item. For example, if the agent compares *B* with *D* and *B* is shown as *B/E*, then *B* ranks above *D* but *E* ranks below it. The answer cannot be inferred, and the best an agent can do is 50%. More than that, 50% is what every agent scores on average. The same display, here *B/E* vs *D*, also arises when *E* is the real item and *B* the merged one, and then the correct answer is reversed. Because *X/Z* and *Z/X* are the same input, nothing distinguishes the two cases, and the two occur equally often. The three items are drawn as a uniformly random ordered triple (*x, y, z*) of distinct items, redrawn until *z* is the highest or the lowest of the three, and the merged item is then fixed by the rule above. A display *X/Z* vs *Y*, with *Y* ranked between *X* and *Z*, arises from exactly two triples, (*X, Y, Z*) and (*Z, Y, X*), which are equally likely and have opposite answers; the same holds with the ambiguous item in the second slot. Any policy, however it answers, is therefore correct on half of these trials in expectation. Test triples are drawn independently of the training trials. Blocking trials therefore check that no information about the real item leaks into the input; they cannot show that an agent reasons.

#### Uncertain learning

Here ambiguity is in the training trials, not in the test. Before each episode we pick two items for each agent, uniformly among all pairs of the episode’s items and independently for each agent and each episode, and make them indistinguishable from each other in all training trials; in the test trials every item is fully visible. At evaluation (8 items) each of the 28 pairs, adjacent pairs and *A/H* included, is merged with probability 1*/*28. If the merged pair is *A* and *D*, for example, the agent sees *A/D* whenever *A* or *D* appears in a training trial. Some test pairs then have no determined answer. For the merged pair *A/D* these are *AB*, *AC*, *AD*, *BD* and *CD*: the pairs whose two items lie between *A* and *D* (inclusive) and include at least one of them. We call such a test trial *impossible*. As with blocking trials, 50% on impossible trials is guaranteed for every agent: swapping the ranks of the two merged items gives an equally likely episode, because the code is shuffled in every episode, with identical training inputs and the opposite answer on every impossible pair. Because the agent keeps learning during the test trials, the feedback after the first test trial may resolve the ambiguity. We therefore count impossible trials only in the first test trial, and non-impossible trials over all ten test trials.

#### Random uncertainty

Ambiguity is no longer tied to a fixed pair. We fix an *uncertainty rate κ ∈* [0, 1]. In every trial, training and test alike, each of the two shown items is independently made ambiguous with probability *κ*. Each ambiguous item is merged with its own partner, drawn at random from the items not already in the trial, so the two partners differ from each other and from the two real items. At *κ* = 1 the four items of a trial are therefore all different, and every shown item is ambiguous, so the agent never sees a single item unambiguously.

At *κ* = 1 the four items of a test trial, written *X > Y > Z > T*, are split between the two slots in one of three equally likely ways: *easy* (*X/Y* vs *Z/T*), *medium* (*X/Z* vs *Y/T*) and *hard* (*X/T* vs *Y/Z*). We classified every test trial by type. On hard trials, too, every agent scores 50% in expectation.

#### Linking through an ambiguous item

MK show that their network can link two separately learned lists after a few trials with the linking pair. Here there is no linking pair: the two sub-lists can only be connected through an item that is ambiguous. We adapted MK’s list-linking evaluation and used three consecutive episodes, during which the plastic weights are not reset (4000 agents): ten training trials (adjacent pairs) on the first sub-list; ten training trials (adjacent pairs) on the second sub-list; and a single test trial on any pair of *A, … , H*, with no ambiguity. We evaluate the response in this last trial. Its two items are a uniformly random ordered pair of distinct items from *A, … , H*, drawn independently for each agent, so each of the 28 pairs is equally likely, in either slot order. Each agent gives one trial, so the number of trials per pair is random, binomial with *n* = 4000 and *p* = 1*/*28: about 143 on average (s.d. *≈* 12), and 116 to 167 in our runs. Each of the three evaluations (two linking experiments and the baseline) was run once with a fixed seed.

In *simple linking* the first sub-list is *A, B, C, D/E* and the second *E/D, F, G, H*, so *D* and *E* are indistinguishable in both. As a baseline we use MK’s standard evaluation without ambiguity, with only one test trial after the 20 training trials, on 4000 agents with the test pair drawn as in the linking experiments. As in MK’s standard evaluation, the baseline uses MK’s random items, not the structured code. In *abstract linking* the first sub-list is *A, B, C, D/H* and the second *D/H, E, F, G, H/D*, so *D* and *H* are indistinguishable. In the first sub-list the ambiguous item always ranks below *A*, *B* and *C*. In the second it sometimes ranks above the other items (as *D*, above *E*) and sometimes below them (as *H*, below *G*). An agent that links the two sub-lists should infer that *E*, *F* and *G* rank below *A*, *B* and *C*. We also pool the correct trials over the nine cross-list pairs (*A*, *B* or *C* with *E*, *F* or *G*). Each agent gives one test trial, so the pooled accuracy is the number of correct trials over these pairs divided by their total number.

#### Preliminary condition: random bit dropout

Before building the structured code we tried a simpler form of partial observability. At the stimulus step, each of the 30 stimulus bits (15 per item) is set to zero independently with a fixed probability, the distortion rate. Training and test trials were distorted at the same rate. We also meta-trained two networks at a distortion rate of 0.25.

### 2.5 Learning time: a Wilcoxon stopping rule

A fixed budget of episodes cannot tell how long it takes to learn the task at a given *κ*. We therefore used a stopping rule based on a nonparametric test, applied identically for every *κ* so that stopping times can be compared. After each meta-training episode *t* we record *a_t_*, the batch mean of the accuracy over its 10 test trials. It is logged every ten episodes, giving the sequence (*a*_0_*, a*_10_*, a*_20_*, …*). Let *W_t_* be the last *n* = 50 logged values at episode *t*, covering the preceding 500 episodes, and let *θ* be a target accuracy. With *d_i_* = *a_i_ − θ* for *a_i_ ∈ W_t_*, we test

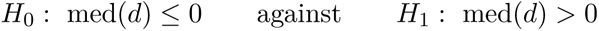

with the one-sided one-sample Wilcoxon signed-rank test (Wilcoxon, 1945) at *α* = 0.01, discarding zero differences. The test runs after every episode from episode 490, the first with a full window. The crossing time *T_θ_* is the first episode at which *H*_0_ is rejected (*T_θ_* = *∞* if it never is).

Two thresholds are monitored. Rejection at *θ* = 0.5 means performance is significantly above chance; *T*_0.5_ is recorded as a candidate onset of learning and does not affect the run. Rejection at *θ* = 0.6 is taken as evidence that the agent has acquired the task, and meta-training stops at *T*_0.6_. Rejection at 0.6 implies rejection at 0.5 on the same window, so *T*_0.5_ *≤ T*_0.6_. The log, (*T*_0.5_*, T*_0.6_) and the network parameters are saved at termination, so a stopped network can be evaluated like the others. Because the test is repeated after every episode, its effective *α* is larger than 0.01; Section 3.4 shows that this matters for *T*_0.5_.

### 2.6 Reference agents at *κ* = 1

#### Ceiling

Suppose the ordering is fully known. For *X/Y* vs *Z/T* the answer is always *>*, so 100% can be answered correctly. For *X/Z* vs *Y/T* the answer is *>* with probability 75%, so answering *>* is optimal and gives 75%. For *X/T* vs *Y/Z* either answer is right with probability 50%. The three cases are equally likely, so even with full knowledge of the ordering, accuracy cannot exceed 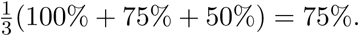

#### Bayesian agent

We implemented an algorithmic agent that does exact Bayesian inference over the unknown ordering and simulated it on the same task as the networks (8 items, 20 training and 10 test trials, 2000 agents). Its prior makes all 8! = 40 320 orderings equally likely. In each slot the agent knows which two items are merged but not which one is real; this is exactly the information in the input, since the ambiguous stimulus is symmetric in the two items and different for every pair. From the reward it recovers the correct answer of every trial, training and test, and it uses all previous trials for the next answer. It is not told that the real items of every training trial are adjacent, because nothing in the input says so.

Let 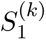 and 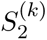 be the two-item sets shown in the first and second slot of trial *k*, and *o_k_ ∈* {*>, <*} its correct answer. For an ordering *π*, write *x >_π_ y* if *x* is ranked above *y*. Since each item in a slot is equally likely to be the real one, independently across slots,

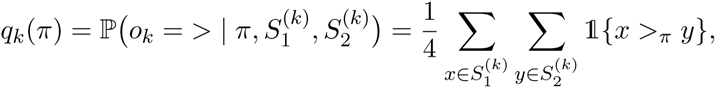

and the likelihood of the observed answer is *L_k_*(*π*) = *q_k_*(*π*) if *o_k_* = *>* and 1 *− q_k_*(*π*) otherwise. In the agent’s model the slots carry no information about the ordering and the trials are independent given the ordering, so with the uniform prior

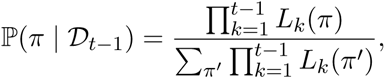

where *D_t−_*_1_ contains the slots and answers of trials 1*, … , t−* 1. The probability that the answer of trial *t* is *>* is then

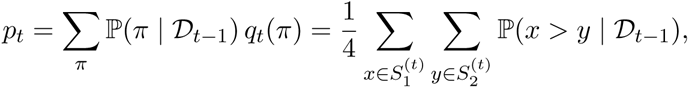

the average, over the four possible pairs of real items, of the posterior probability that the first ranks above the second. The agent answers *>* if 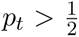 and < otherwise. Exact ties go to *<*; apart from the first trial they occur in about 0.02% of test trials. In practice each agent keeps a weight *w*(*π*) for every ordering, starting at 1, and after each feedback multiplies every weight by the integers 4*q_t_*(*π*) or 4(1 *− q_t_*(*π*)), so the weights stay exact integers; the common factor cancels. With only 40 320 orderings the posterior is computed exactly, without sampling. The same rule is used in training trials, but only test accuracy is reported. We also simulated an agent that does use the adjacency constraint, that is, exact Bayesian inference under the true generative process.

### 2.7 Neural analyses

We repeated the analyses of MK’s Figs. 4 and 5 for MK’s network in the *κ* = 1 environment (2000 agents, one episode each). As in MK, *w*_out_ is the difference of the two rows of the output weight matrix, with a positive projection meaning “choose item 1”. We recorded *m*(*t*) at every step. We ran principal component analysis (PCA) on the activity *r*(*t*) at the response step of each trial, and report the correlation between the first principal component (PC1) and *w*_out_.

To probe the encoding of ambiguous items, for each agent we froze the plastic weights after the 20 training trials, presented the ambiguous stimulus *X/Z* alone in the first slot (second slot empty), and recorded its response-step representation *ψ_t_*_2_(*X|Z*). We then averaged corr(*ψ_t_*_2_(*X|Z*)*, w*_out_) over the 2000 agents. The diagonal *X/X* is the unambiguous item *X*. We fitted the 28 off-diagonal means with an additive model *f* (*X*) + *f* (*Z*) by least squares. We also fitted the same model to the 28 off-diagonal values of agent 0 alone. To follow how the encoding develops, we meta-trained one new network at *κ* = 1 with the stopping rule and repeated the probe every 1000 episodes and at *T*_0.6_, on the same 2000 evaluation episodes (*κ* = 1, 8 items) at every snapshot.

### 2.8 Evaluation and statistics

Unless stated otherwise, each evaluation runs 2000 agents in parallel, each on its own episode with its own items. Uncertain learning with MK’s network uses 5000 agents, so that more impossible trials occur, and the linking experiments use 4000. We report test accuracy, the fraction of correct responses over the test trials, and split it into adjacent and non-adjacent pairs where useful. For 95% confidence intervals (CIs) we bootstrap over agents (Efron, 1979): each agent contributes its number of correct test trials and its number of test trials, and accuracy is the ratio of the two sums. The single-network evaluations in Tables 1 and 2 use 10^4^ bootstrap resamples. Per-pair accuracies in the linking experiments are shown with Wilson intervals (Wilson, 1927).

**Table 1:** Test accuracy (%) of MK’s pretrained network, 2000 agents, 20 000 test trials per condition. CIs are bootstrapped over agents; they were not computed for the first two rows. Adjacent and non-adjacent accuracies are not given for the ambiguity rows, because adjacency is not defined for an ambiguous item.

| Condition | Overall | Adjacent | Non-adjacent | 95% CI (overall) |
|---|---|---|---|---|
| No ambiguity (MK’s items) | 91.54 | 86.45 | 93.28 | – |
| Bit dropout, rate 0.1 | 84.80 | 75.55 | 87.88 | – |
| Non-blocking ambiguity | 96.64 | – | – | [96.36, 96.90] |
| Blocking ambiguity | 49.78 | – | – | [48.81, 50.19] |

**Table 2:** Uncertain learning, single networks: MK’s network (5000 agents) and a network meta-trained with uncertain learning for 50 000 episodes (2000 agents). Accuracies in %, 95% bootstrap CIs in brackets. Impossible trials are counted in the first test trial only, non-impossible trials over all ten.

|  | MK's network | Meta-trained |
|---|---|---|
| Overall | 87.32 | 87.82 |
| Adjacent | 79.89 | 82.13 |
| Non-adjacent | 89.80 | 89.72 |
| Impossible | 47.51 [44.33, 50.82] | 46.49 [42.86, 52.97] |
| number of trials | 922 | 385 |
| Non-impossible | 90.75 [90.36, 91.34] | 91.83 [90.98, 91.96] |
| number of trials | 41 171 | 16 395 |

For the repeated runs we fixed one set of evaluation episodes per condition, 2000 for each value of *κ* and 5000 for uncertain learning. All networks of a condition, including MK’s network, are evaluated on exactly these episodes, with the same random numbers used to sample their responses, so differences between them come from the networks alone. CIs are 95% percentile bootstrap intervals over agents (10^5^ resamples), with the same resamples for all networks of a condition. Across seeds we report mean *±* s.e.; because all seeds are evaluated on the same episodes, the s.e. reflects differences between networks, not between episode sets. For the trial-type analysis of single networks, BCa intervals (Efron, 1987) agree with the percentile intervals to within 0.01 points.

## 3 Results

### 3.1 Accuracy under blocking and non-blocking ambiguity

We first tested MK’s network, which never saw ambiguity during meta-training, on test trials in which one item is ambiguous (Table 1). In the non-blocking condition, where the answer is still determined, accuracy is 96.64%, CI [96.36, 96.90]. This is higher than without ambiguity (91.54% on MK’s items, and around 93% on our code without zeroing). The cause is not clear. One possibility, which we have not tested, is that an ambiguous item is read out roughly as the average of its two items (Section 3.6). When the merged-in item lies outside the compared pair, this average lies farther from the other item than the real item does, and accuracy rises with distance (MK). When it lies between them, the average lies closer. We have not tested whether the first case outweighs the second. In the blocking condition, where the answer is undetermined, accuracy is 49.78%, CI [48.81, 50.19], which contains chance. As explained in Section 2.4, any agent scores 50% on these trials on average, so this result confirms that the task leaks no information; it is not evidence about the network. The informative result is the non-blocking accuracy: although it was never trained on ambiguous items, the network stays accurate when the ambiguity does not affect the answer. Whether it actually guesses on blocking trials, that is, chooses each option with probability near one half rather than answering confidently and being right half the time, we have not measured.

We built the structured code after a simpler attempt. With random bit dropout, a less controlled form of partial observability, accuracy falls from 91.54% to 84.80% at a distortion rate of 0.1 (Table 1) and keeps falling as the rate increases. Two networks meta-trained at a distortion rate of 0.25 performed slightly worse than MK’s network across rates; whether they converged to MK’s passive solution is a guess we have not checked. Because any bit can vanish and an item can become close to several others, dropout mixes many effects at once and is hard to interpret.

### 3.2 Ambiguity during learning

In uncertain learning two items are merged in all training trials and every item is visible at test. On impossible trials, whose answer the training trials left undetermined, MK’s network is at 47.51%, CI [44.33, 50.82] (922 trials), consistent with chance, as it must be for any agent. On non-impossible trials it is at 90.75%, CI [90.36, 91.34] (41 171 trials) (Table 2).

A network meta-trained on uncertain-learning episodes for 50 000 episodes converged (Figure 1). It stays at chance on impossible trials (46.49%, CI [42.86, 52.97], 385 trials) and reaches 91.83%, CI [90.98, 91.96], on non-impossible ones. This single network appeared slightly better than MK’s network on non-impossible trials, but the five repeated runs do not reproduce that (Table 3). Evaluated on one fixed set of 5000 episodes, all five are at chance on impossible trials, with accuracies between 47.77% and 49.89% and every CI containing 50%. On non-impossible trials they reach 88.13% to 89.17% (mean 88.57 *±* 0.21%), below MK’s network (90.44%, CI [90.13, 90.77]). The single network was trained for 50 000 episodes and the five seeds for 20 000, so the difference may come from the length of meta-training; we have not tested this. On the same episodes MK’s network is slightly below chance on impossible trials (46.09%, CI [42.84, 49.36]), whereas the earlier evaluation gave 47.51%, CI [44.33, 50.82]. Since every agent scores 50% on impossible trials in expectation, this deviation reflects the particular set of episodes (all six networks are evaluated on the same episodes), unless the episode generator is asymmetric, which we have not checked.

**Figure 1:**
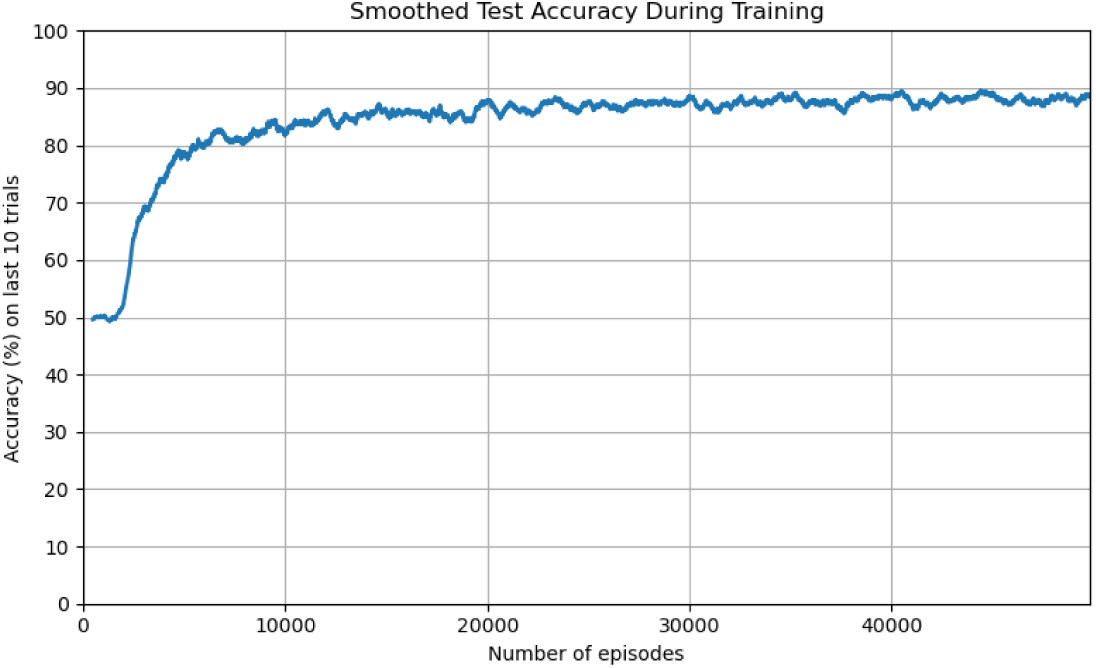
Meta-training with uncertain learning: mean accuracy over the test trials, smoothed (each point averages its neighbours, window 50; cf. MK Fig. 1f).

**Table 3:** Uncertain learning, repeated runs: five networks meta-trained with uncertain learning (20 000 episodes each) and MK’s network, on one fixed set of 5000 evaluation episodes. Accuracies in %; impossible and non-impossible accuracies with 95% bootstrap CIs over agents. Impossible trials are counted in the first test trial only (896 trials per network), non-impossible trials over all ten (41 036 trials per network). Mean ± s.e. over the five seeds.

| Network | Overall | Adjacent | Non-adjacent | Impossible | Non-impossible |
|---|---|---|---|---|---|
| Seed 1 | 84.82 | 75.86 | 87.80 | 49.89 [46.60, 53.14] | 88.18 [87.84, 88.52] |
| Seed 2 | 84.81 | 75.56 | 87.89 | 49.89 [46.60, 53.17] | 88.13 [87.79, 88.46] |
| Seed 3 | 85.82 | 77.04 | 88.75 | 47.77 [44.50, 51.06] | 89.17 [88.84, 89.50] |
| Seed 4 | 85.45 | 76.90 | 88.30 | 48.77 [45.50, 52.04] | 88.92 [88.59, 89.26] |
| Seed 5 | 85.21 | 76.52 | 88.11 | 48.33 [45.01, 51.60] | 88.47 [88.14, 88.81] |
| Mean ± s.e. | 85.22 ± 0.19 | 76.38 ± 0.29 | 88.17 ± 0.17 | 48.93 ± 0.42 | 88.57 ± 0.21 |
| MK's network | 86.93 | 79.52 | 89.40 | 46.09 [42.84, 49.36] | 90.44 [90.13, 90.77] |

### 3.3 Meta-training converges when every item is ambiguous

With random uncertainty, meta-training converged at every rate we tried: *κ* = 0, 0.2, 0.4, 0.6, 0.8, 0.9 and 1 (Figure 2). At the end of meta-training *κ* = 1 is below *κ* = 0.9, but its accuracy starts to rise earlier, together with *κ* = 0.4, 0.6 and 0.8. We have no explanation for this yet. Evaluated in its own environment, the network meta-trained at *κ* = 0.9 has an accuracy CI of [63.31, 64.68], against [64.56, 64.95] for MK’s network. At *κ* = 1 the CIs are [61.20, 62.64] for the network meta-trained there and [62.59, 63.96] for MK’s network (Table 6).

**Figure 2:**
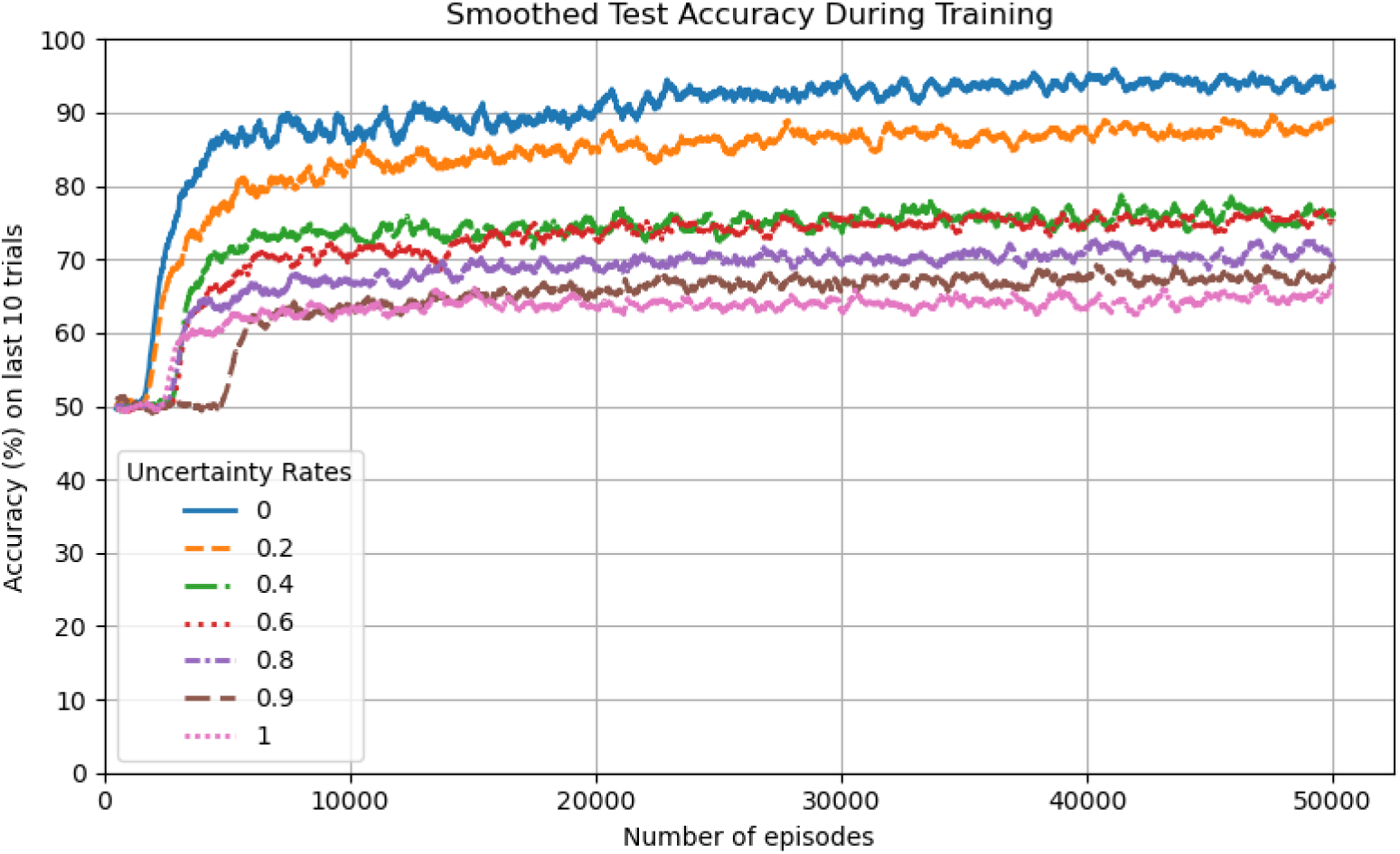
Meta-training with random uncertainty, *κ ∈* {0, 0.2, 0.4, 0.6, 0.8, 0.9, 1}. Mean test accuracy, smoothed (each point averages its neighbours, window 50).

The five repeated runs per condition agree closely with each other: across seeds, the s.d. of the overall accuracy is 0.13, 0.12 and 0.70 points at *κ* = 0, 0.5 and 1 (Table 4). At *κ* = 0 the seeds reach 91.94% to 92.25%, and MK’s network 93.77%, CI [93.41, 94.12], above every seed. At *κ* = 0.5 the seeds reach 73.12% to 73.40%, and MK’s network 73.79%, CI [73.17, 74.40], which overlaps the CI of every seed. At *κ* = 1 the seeds reach 58.51% to 60.34% (mean 59.52 *±* 0.32%), and MK’s network 63.16%, CI [62.47, 63.84]. MK’s network, which never saw ambiguity, is therefore better than every network meta-trained at *κ* = 1. It is also better than every seed at *κ* = 0 (92.17 *±* 0.06% against 93.77%), where the seeds were trained without ambiguity. Part of the gap at *κ* = 1 may therefore come from our shorter meta-training rather than from ambiguity. MK’s network was meta-trained for 30 000 episodes with batches of 32 agents (MK, Fig. 1f; nbiter = 30 000 in their code). That is more than the 20 000 episodes of our *κ* = 0 and *κ* = 0.5 seeds and the 5140–7390 of our *κ* = 1 seeds, but fewer than the 50 000 of our single networks. The five seeds are also below the earlier single network (61.84%, Table 6), which was trained with the fixed budget of 50 000 episodes, whereas the seeds stopped at *T*_0.6_, between episodes 5140 and 7390. Budget and stopping rule are confounded here, and we have not tested whether longer meta-training closes the gap. The single network was meta-trained for longer than MK’s network, and in the same evaluation run its CI overlaps that of MK’s network (62.85%, [62.12, 63.58]; Table 6).

**Table 4:** Random uncertainty, repeated runs: overall test accuracy (%) with 95% bootstrap CIs over agents, on one fixed set of 2000 evaluation episodes per *κ* (the same for all six networks). At *κ* = 0 and *κ* = 0.5 the seeds were meta-trained for 20 000 episodes; at *κ* = 1 meta-training stopped at *T*_0.6_. Mean *±* s.e. over the five seeds.

| Network | *κ* = 0 | *κ* = 0.5 | *κ* = 1 |
|---|---|---|---|
| Seed 1 | 92.25 [91.88, 92.62] | 73.33 [72.70, 73.97] | 60.34 [59.64, 61.02] |
| Seed 2 | 92.24 [91.86, 92.62] | 73.12 [72.49, 73.76] | 59.21 [58.49, 59.92] |
| Seed 3 | 92.19 [91.81, 92.58] | 73.16 [72.54, 73.78] | 58.51 [57.80, 59.23] |
| Seed 4 | 91.94 [91.55, 92.31] | 73.40 [72.78, 74.02] | 59.98 [59.28, 60.69] |
| Seed 5 | 92.25 [91.87, 92.62] | 73.23 [72.62, 73.84] | 59.54 [58.84, 60.24] |
| Mean ± s.e. (seeds) | 92.17 ± 0.06 | 73.25 ± 0.05 | 59.52 ± 0.32 |
| MK's network | 93.77 [93.41, 94.12] | 73.79 [73.17, 74.40] | 63.16 [62.47, 63.84] |

### 3.4 Learning takes longer as ambiguity grows

Under the Wilcoxon stopping rule, both crossing times grow with *κ* in single runs (Figure 3, Table 5): *T*_0.6_ goes from 2320 at *κ* = 0.4 to 6510 at *κ* = 1. The exception is *κ* = 0.95, which crosses earlier than *κ* = 0.9. Each of these values of *κ* was run once.

**Figure 3:**
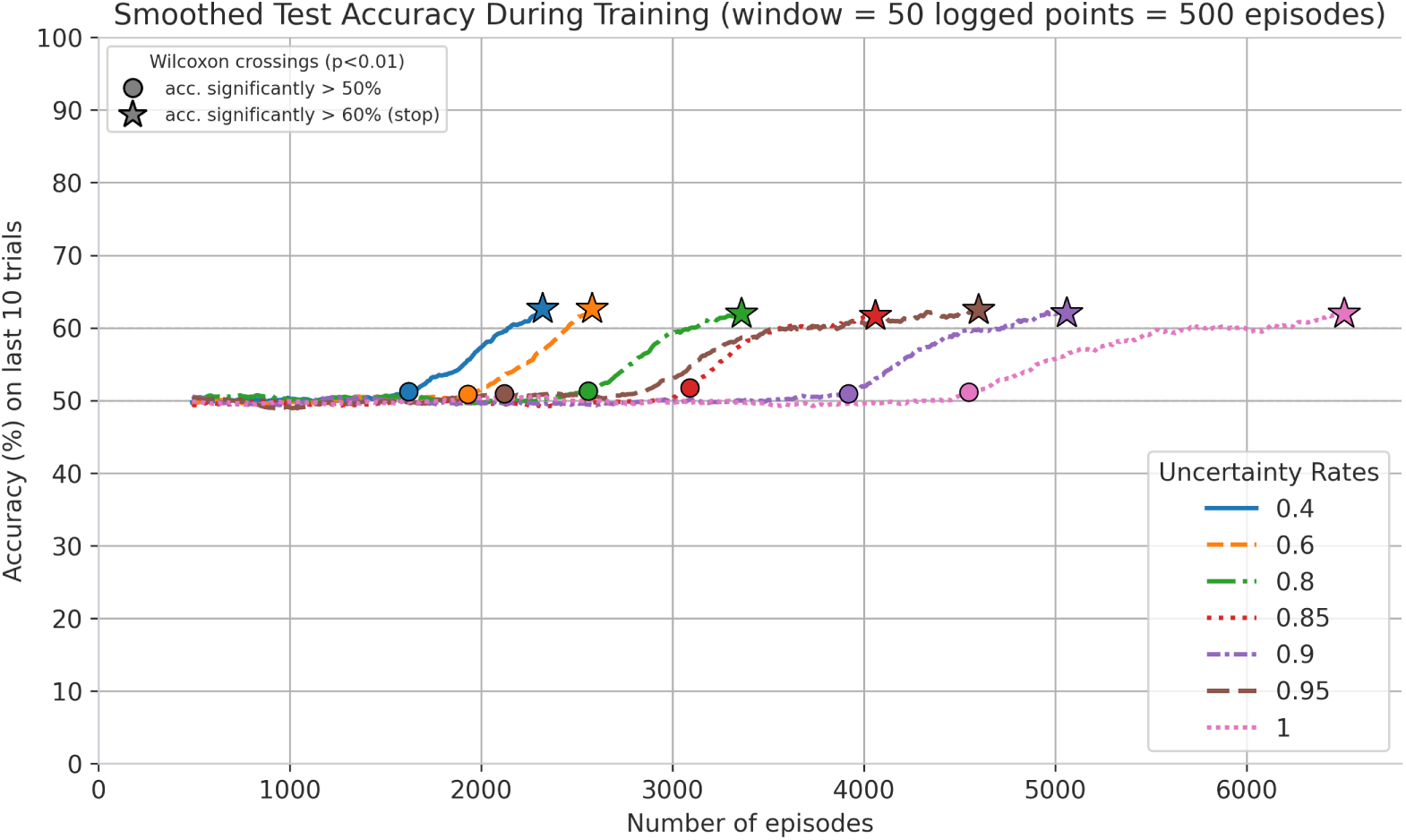
Meta-training under the Wilcoxon stopping rule, *κ ∈* {0.4, 0.6, 0.8, 0.85, 0.9, 0.95, 1}, smoothed with window 50, the same 500-episode window used by the test. Circles mark *T*_0.5_, stars mark *T*_0.6_ (end of training).

**Table 5:** Crossing episodes under the Wilcoxon criterion (*α* = 0.01, window of 500 episodes). Top: single runs per *κ*. Bottom: five seeds per condition; at *κ* = 1 meta-training stopped at *T*_0.6_, in the other conditions crossings were recorded while meta-training continued to 20 000 episodes. *†*: the same test, applied to the 500 episodes following *T*_0.5_, does not reject chance (*p ≥* 0.01).

| *κ* | *T*<sub>0.5</sub> | *T*<sub>0.6</sub> |  |  |  |  |  |  |
|---|---|---|---|---|---|---|---|---|
| 0.4 | 1620 | 2320 |  |  |  |  |  |  |
| 0.6 | 1930 | 2580 |  |  |  |  |  |  |
| 0.8 | 2560 | 3360 |  |  |  |  |  |  |
| 0.85 | 3090 | 4060 |  |  |  |  |  |  |
| 0.9 | 3920 | 5060 |  |  |  |  |  |  |
| 0.95 | 2120 | 4600 |  |  |  |  |  |  |
| 1 | 4550 | 6510 |  |  |  |  |  |  |
|  | *κ* = 0 |  | *κ* = 0.5 |  | *κ* = 1 |  | Uncert. learn. |  |
| Seed | *T*<sub>0.5</sub> | *T*<sub>0.6</sub> | *T*<sub>0.5</sub> | *T*<sub>0.6</sub> | *T*<sub>0.5</sub> | *T*<sub>0.6</sub> | *T*<sub>0.5</sub> | *T*<sub>0.6</sub> |
| 1 | 1390 | 1920 | 700<sup>†</sup> | 2590 | 2720 | 6280 | 1590 | 2070 |
| 2 | 2190 | 3040 | 2970 | 3550 | 3300<sup>†</sup> | 6910 | 3390 | 3850 |
| 3 | 1580 | 2220 | 2290 | 3080 | 510<sup>†</sup> | 5140 | 2180 | 2760 |
| 4 | 2320 | 2720 | 1710<sup>†</sup> | 3550 | 1820<sup>†</sup> | 7390 | 1460<sup>†</sup> | 2890 |
| 5 | 1700 | 2160 | 2340 | 2990 | 2940 | 5790 | 1650 | 2560 |
| Mean | 1836 | 2412 | 2002 | 3152 | 2258 | 6302 | 2054 | 2826 |
| s.e. | 179 | 204 | 382 | 182 | 501 | 398 | 356 | 291 |

**Table 6:** Test accuracy (%) at *κ* = 1 by trial type, with 95% percentile bootstrap CIs over agents (10^5^ resamples). Top: single networks, in a separate evaluation run (2000 agents per network; between 6580 and 6808 trials per type), so overall values differ slightly from the first evaluation. Bottom: the five seeds (weights at *T*_0.6_) and MK’s network on the evaluation episodes of Table 4 (easy 6 629, medium 6 605, hard 6 766 trials per network). Reference agents are described in Section 2.6. Easy: *X/Y* vs *Z/T*; medium: *X/Z* vs *Y/T*; hard: *X/T* vs *Y/Z*, with *X > Y > Z > T*. *∗*Single network meta-trained at *κ* = 1 for 50 000 episodes.

|  | Easy | Medium | Hard | Overall |
|---|---|---|---|---|
| Ceiling (ordering known) | 100 | 75 | 50 | 75 |
| Bayesian, no adjacency | – | – | – | 64.51 [63.83, 65.18] |
| MK's network | 78.42 [77.36, 79.45] | 59.98 [58.76, 61.20] | 50.32 [49.08, 51.54] | 62.85 [62.12, 63.58] |
| Trained<sup>*</sup> | 75.24 [74.16, 76.32] | 59.44 [58.25, 60.65] | 50.87 [49.66, 52.06] | 61.84 [61.16, 62.53] |
| Seed 1 | 72.36 [71.22, 73.49] | 58.67 [57.47, 59.86] | 50.18 [48.96, 51.38] | 60.34 |
| Seed 2 | 70.66 [69.50, 71.81] | 56.74 [55.54, 57.95] | 50.40 [49.19, 51.60] | 59.21 |
| Seed 3 | 68.73 [67.52, 69.94] | 56.64 [55.41, 57.86] | 50.34 [49.14, 51.54] | 58.51 |
| Seed 4 | 71.99 [70.84, 73.12] | 57.52 [56.27, 58.76] | 50.64 [49.46, 51.81] | 59.98 |
| Seed 5 | 71.26 [70.13, 72.39] | 57.41 [56.17, 58.65] | 50.13 [48.91, 51.35] | 59.54 |
| Mean ± s.e. (seeds) | 71.00 ± 0.64 | 57.40 ± 0.36 | 50.34 ± 0.09 | 59.52 ± 0.32 |
| MK's network | 79.59 [78.54, 80.62] | 60.82 [59.65, 61.98] | 49.35 [48.13, 50.56] | 63.16 |

The repeated runs show how much of this pattern survives seed-to-seed variation (Table 5). At *κ* = 1, *T*_0.6_ ranges from 5140 to 7390 (mean 6302 *±* 398), and the single runs at *κ* = 1 (6510, and 6220 in the run of Section 3.7) lie within this range. Every seed at *κ* = 1 needs more episodes than every seed of the other three conditions, whose largest *T*_0.6_ is 3850. Between *κ* = 0 (2412 *±* 204) and *κ* = 0.5 (3152 *±* 182) the means increase, but the ranges overlap (1920 to 3040, and 2590 to 3550). The s.d. of *T*_0.6_ across seeds is 456, 407, 890 and 652 episodes for *κ* = 0, *κ* = 0.5, *κ* = 1 and uncertain learning. Differences of this size between single runs, such as *κ* = 0.4 against *κ* = 0.6 (2320 against 2580) or *κ* = 0.9 against *κ* = 0.95 (5060 against 4600), cannot be interpreted from one run each. What the seeds do support is that full ambiguity (*κ* = 1) slows meta-training relative to *κ ≤* 0.5 and uncertain learning.

*T*_0.5_ is not a reliable onset of learning. In 6 of the 20 repeated runs, the same test applied to the 500 episodes after *T*_0.5_ does not reject chance: accuracy returned to chance after crossing, and the test became significant again, on a window lying entirely after *T*_0.5_, only 760 to 3080 episodes later. This is consistent with the inflated effective *α* of testing after every episode. *T*_0.6_ does not show this problem: in the 15 runs that continued after *T*_0.6_, the mean accuracy over the following 500 episodes was between 64.8% and 72.7%. We therefore interpret only *T*_0.6_.

### 3.5 What accuracy is achievable at *κ* = 1?

At *κ* = 1 even an agent that knows the ordering cannot exceed 75% (Section 2.6). The Bayesian agent, which infers the ordering but does not use adjacency, answered 64.505% of the test trials correctly (12 901 of 20 000), CI [63.83%, 65.18%] (10 000 resamples of the 2000 per-agent accuracies; percentile and BCa intervals coincide). The agent that also uses adjacency reached 73.0% (single simulation, 2000 agents), close to the ceiling. MK’s network (63.16%, CI [62.47, 63.84] on the repeated-run episodes; [62.59, 63.96] in the first evaluation) lies between chance and the Bayesian agent without adjacency, and the five networks meta-trained at *κ* = 1 lie below both (Tables 4 and 6). No network approaches the agent that uses adjacency.

Splitting test trials by type locates the gap to the ceiling (Table 6). All networks are at chance on hard trials, as any agent must be, and every CI on hard trials contains 50%. On medium trials, where 75% is achievable, both single networks reach about 60%, about 15 points below the ceiling; on the repeated-run episodes MK’s network reaches 60.82% and the seeds 56.64% to 58.67%. On easy trials, where 100% is achievable, MK’s network reaches 79.59%, CI [78.54, 80.62], and the seeds 68.73% to 72.36%, with no overlap. On average MK’s network is 8.6 points better than the seeds on easy trials and 3.4 points better on medium trials, so most of the difference in overall accuracy comes from easy trials. The single network meta-trained for 50 000 episodes shows the same pattern: easy trials are the only type on which its CI (75.24%, [74.16, 76.32]) does not overlap that of MK’s network (78.42%, [77.36, 79.45]).

### 3.6 How MK’s network handles full ambiguity

The results so far concern behaviour. To see how MK’s network reaches above chance at *κ* = 1 without ever having seen an ambiguous item, we repeated MK’s neural analyses in that environment.

#### The same learning signal and decision axis

The neuromodulatory output *m*(*t*) behaves as in MK (Figure 4). At step 3 it is strongly negative whatever the reward (*≈ −*3.1 after a negative reward, *≈ −*2.6 after a positive one). At step 4 its sign follows the reward: *≈ −*3.1 after a negative reward, and positive after a positive one (median *≈* 1.2). Since the plastic weights change by *m*(*t*)*H*(*t*), learning happens in both correct and incorrect trials, in opposite directions, and the reward is carried by the sign of *m* at step 4. At the response step, PC1 of the activity is aligned with the readout: at trial 20, the last trial whose real items are adjacent, corr(PC1*, w*_out_) = 0.946 (MK report *r >* 0.9), and PC1 explains 28.1% of the variance. The alignment is *≈* 0 in the first trial, when nothing has been learned, and stays at *≈* 0.95 from the second trial to the end of the episode, test trials included (Figure 5). Unlike in MK, the true order is not separated along PC1 at trial 20. We attribute this to the low accuracy on that trial (1094*/*2000 = 54.7%) rather than to a different mechanism, but we have not tested this further.

**Figure 4:**
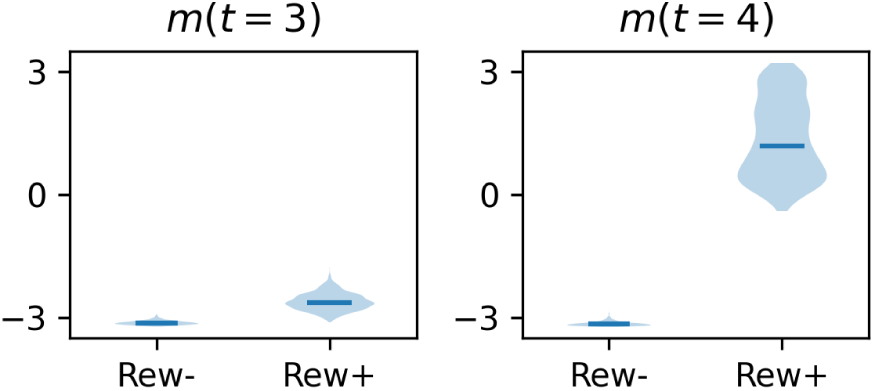
Neuromodulation of MK’s network at *κ* = 1: *m* at steps 3 and 4 in trial 5, 2000 agents, split by reward (cf. MK Fig. 5).

**Figure 5:**
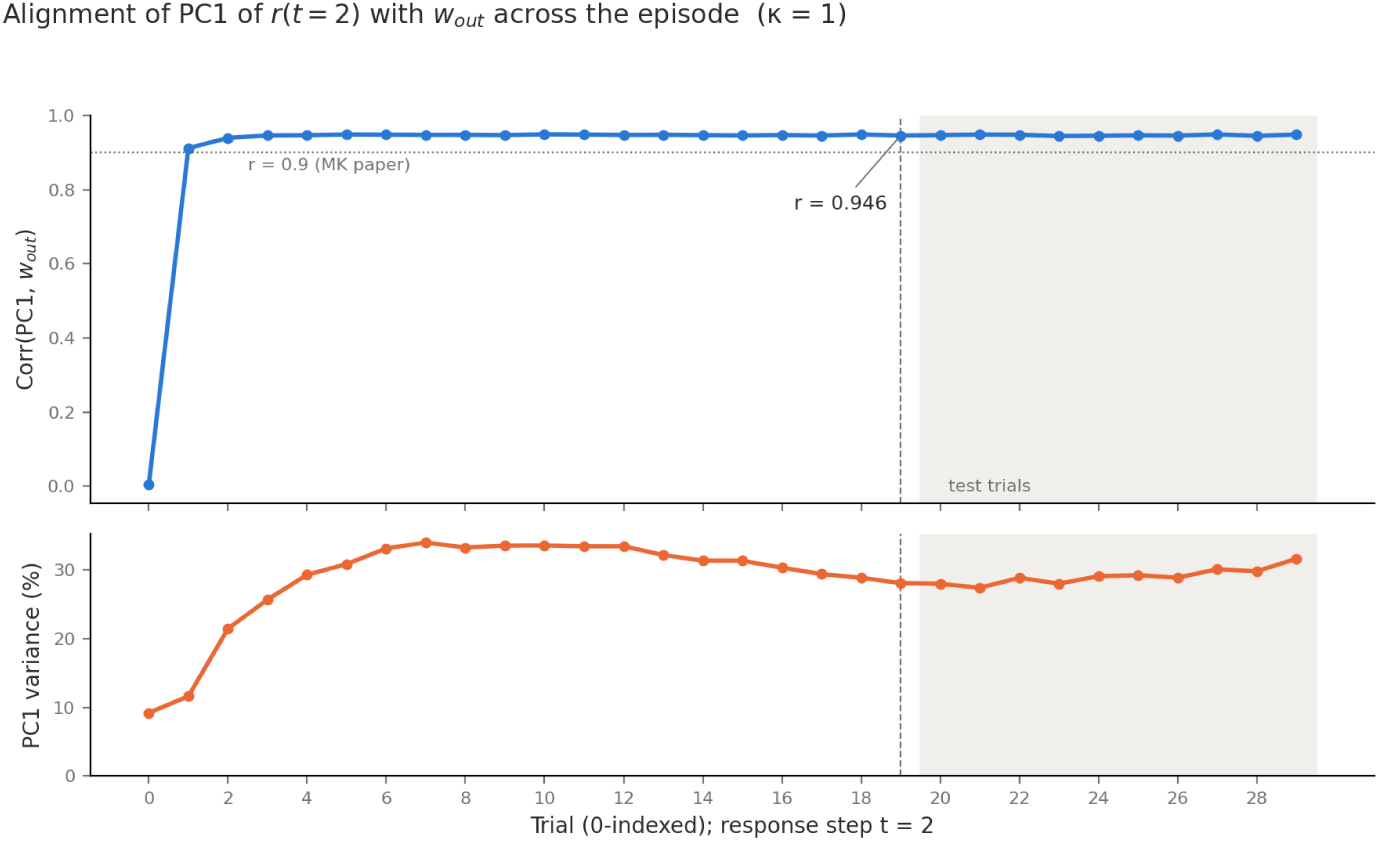
MK’s network at *κ* = 1: corr(PC1*, w*_out_) and the variance explained by PC1 at the response step of every trial. Shaded: test trials. Dashed line: trial 20.

#### Ambiguous items are read out additively

Figure 6 shows the readout of every ambiguous item after learning, measured as corr(*ψ_t_*_2_(*X|Z*)*, w*_out_). The diagonal, the unambiguous items, keeps MK’s monotonic ordering (*A*: 0.26, …, *H*: *−*0.24), at about half the magnitude MK report (*≈ ±*0.5) for the same network learning from unambiguous trials. The 28 off-diagonal pairs were never seen during meta-training. Their mean correlation is almost exactly a sum of one value per item,

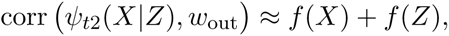

with *R*^2^ = 0.998 and a largest residual of 0.013, at the level of the rounding of the means. The fitted values over all 2000 agents are *f* decreases with rank (*f* (*D*) and *f* (*E*) are equal within rounding), but it is concentrated on the two end items, with a flat middle. The readout is therefore not proportional to the average rank of the pair: a linear fit in the average rank gives only *R*^2^ = 0.83, and *A/G* and *C/E*, which have the same average rank, have correlations 0.14 and 0.04. For the end items the diagonal is only about 70% of the additive prediction 2*f* (*X*), so the additive model describes the ambiguous pairs, not the unambiguous items.

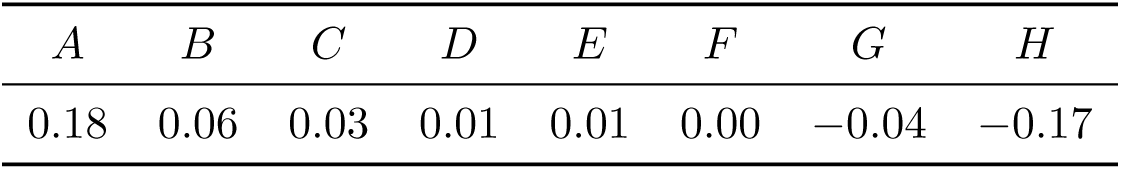

**Figure 6:**
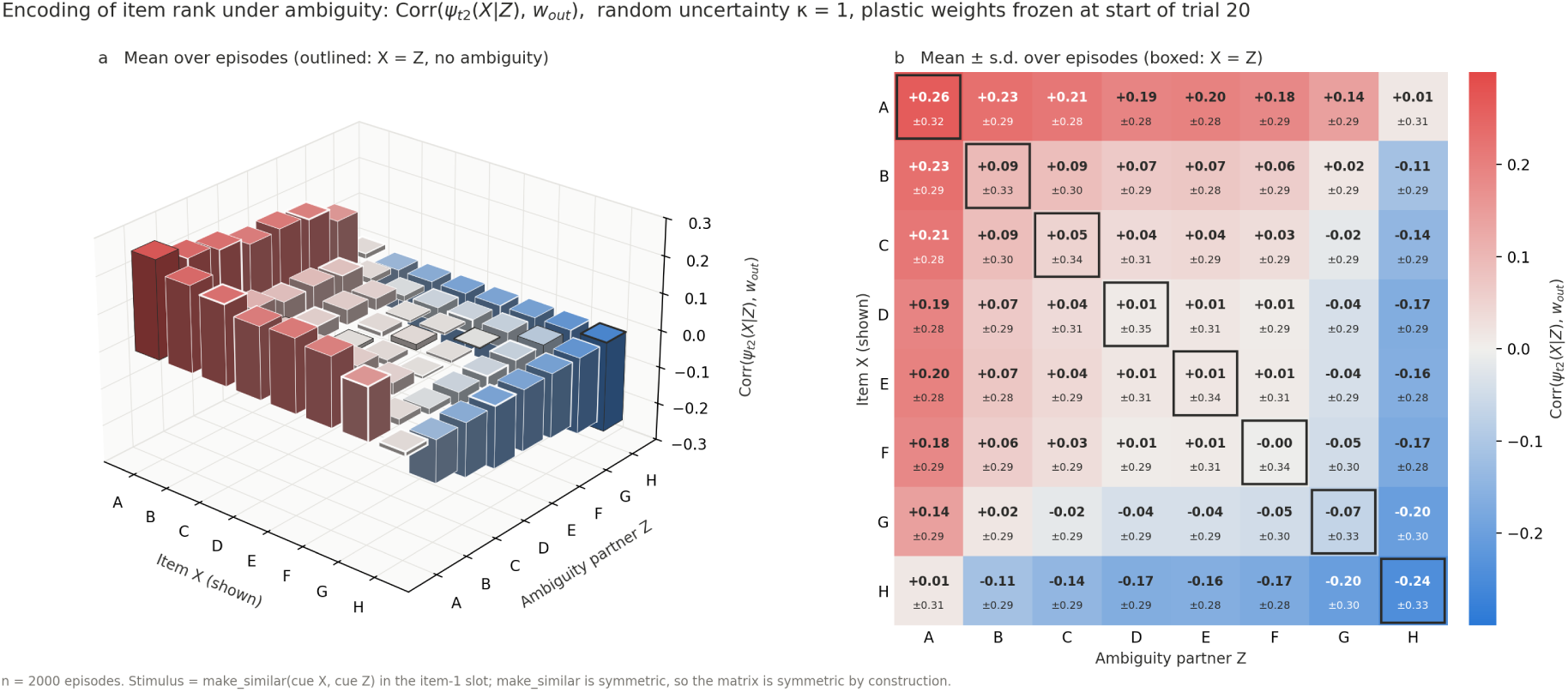
Readout of ambiguous items in MK’s network at *κ* = 1: corr(*ψ_t_*_2_(*X|Z*)*, w*_out_) for every pair *X/Z*, plastic weights frozen after the 20 training trials, 2000 agents. (a) Mean. (b) Mean *±* s.d. The outlined diagonal is the unambiguous item (cf. MK Fig. 4b).

#### The additivity comes from the input

The ambiguous stimulus is the average (*x* + *z*)*/*2 of its two items (Section 2.3), so the feedforward input of an ambiguous slot is the average of the feedforward inputs of its two items. MK’s network never saw ambiguous items during meta-training, so the additive structure cannot be a strategy for pairs acquired by meta-training.

It is inherited from the input, and it survives the network’s nonlinearity well enough to give *R*^2^ = 0.998. What the network learns within the episode, through plasticity, is the value *f* of each individual item. As in MK, the input weights of the two slots are anticorrelated: the correlation between the flattened input weights of the first and second slot is *r* = *−*0.81 (MK report *r ≈ −*0.9; their exact measure may differ). The response-step activity thus approximately represents the difference between the two slots, and the network answers, approximately, by comparing *f* (*x*) + *f* (*z*) for the first slot with *f* (*y*) + *f* (*t*) for the second. We measured *f* with one slot empty; that the two slot readouts combine by subtraction during a full trial is an inference from the anticorrelated input weights, not a direct measurement.

#### Comparing sums is optimal once the values are ordered

Let *X > Y > Z > T* and let *f* be increasing in the ordering. For *X/Y* vs *Z/T* , *f* (*X*) + *f* (*Y*) *> f* (*Z*) + *f* (*T*), so the sum rule answers *>*, which is always correct. For *X/Z* vs *Y/T* , *f* (*X*) *> f* (*Y*) and *f* (*Z*) *> f* (*T*) give *>*, the optimal answer (75%). For *X/T* vs *Y/Z*, either answer is correct with probability 50%. The rule therefore reaches the 75% ceiling for any strictly increasing *f*. The gap between MK’s network (CI [62.59, 63.96]) and the ceiling must then come from how the rule is implemented: values imperfectly learned within 20 training trials, and the stochastic response. We have not measured how much each contributes.

### 3.7 How the encoding develops during meta-training

MK’s network was not trained with ambiguity. To see how a network acquires an encoding when it is, we meta-trained one network at *κ* = 1 with the stopping rule (*T*_0.6_ = 6220 in this run) and repeated the probe every 1000 episodes (Figures 7 and 8). Up to episode 3000, all 64 cells take nearly the same value, which changes from one snapshot to the next (0.05, 0.13, 0.02, 0.07), and test accuracy is at chance (49–50%): only an item-independent part of the representation projects onto *w*_out_. Between episodes 3000 and 4000, as accuracy starts to rise (55.3% at episode 4000), the pairs split into three groups: those containing *A*, those containing *H*, and all others, *A/H* included. The groups then move apart and stabilize. At *T*_0.6_ (test accuracy 58.5% on the probe episodes, which always use 8 items; the mean accuracy of the Wilcoxon window, over episodes with 4 to 8 items, is *≈* 62%), pairs with *A* lie at 0.13–0.15, those with *H* at *−*0.16 to *−*0.14, and all others within *±*0.02.

**Figure 7:**
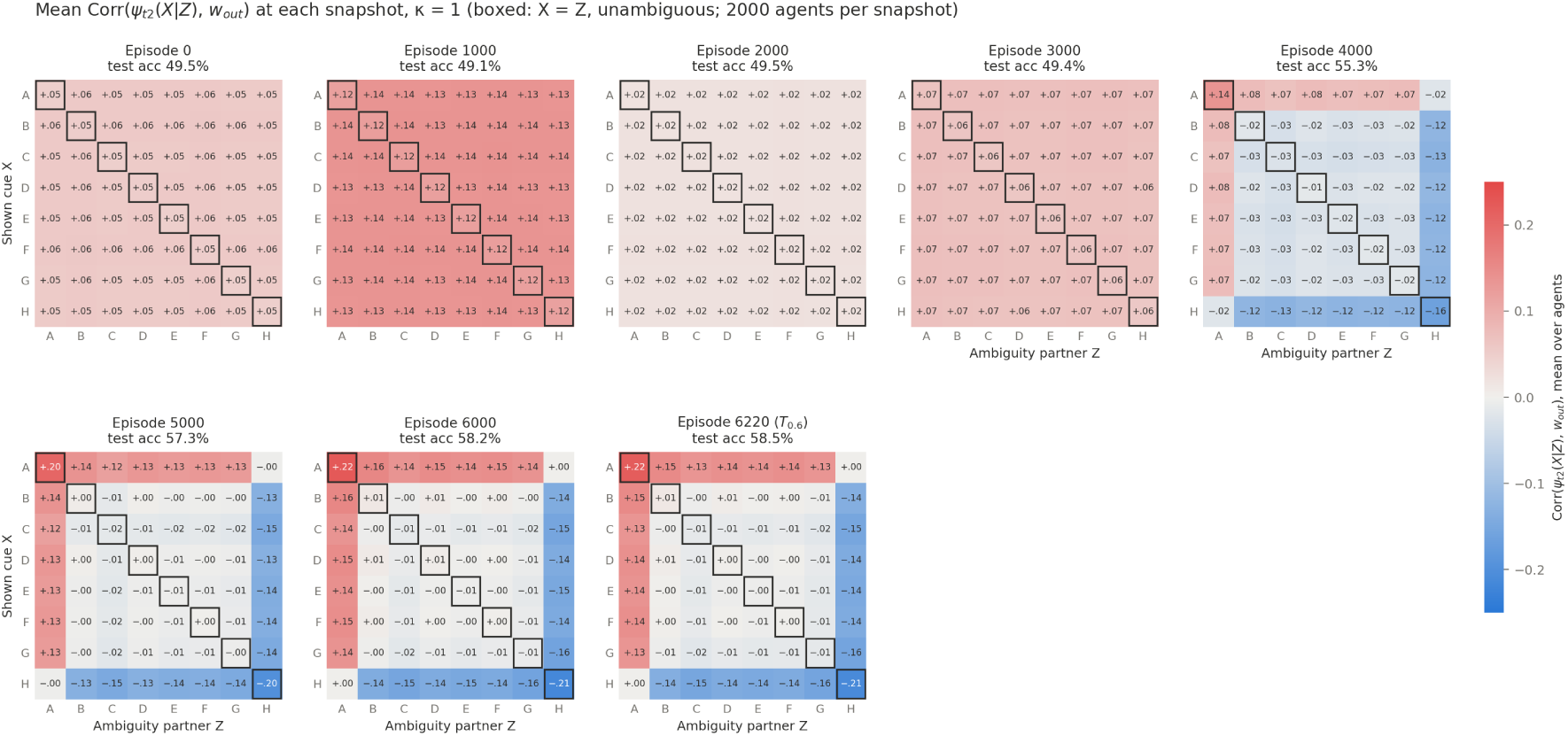
Mean corr(*ψ_t_*_2_(*X|Z*)*, w*_out_) at each snapshot of meta-training at *κ* = 1, plastic weights frozen after the 20 training trials; the same 2000 evaluation episodes at every snapshot. Boxed: *X* = *Z*, the unambiguous item. Titles give the test accuracy on these episodes.

**Figure 8:**
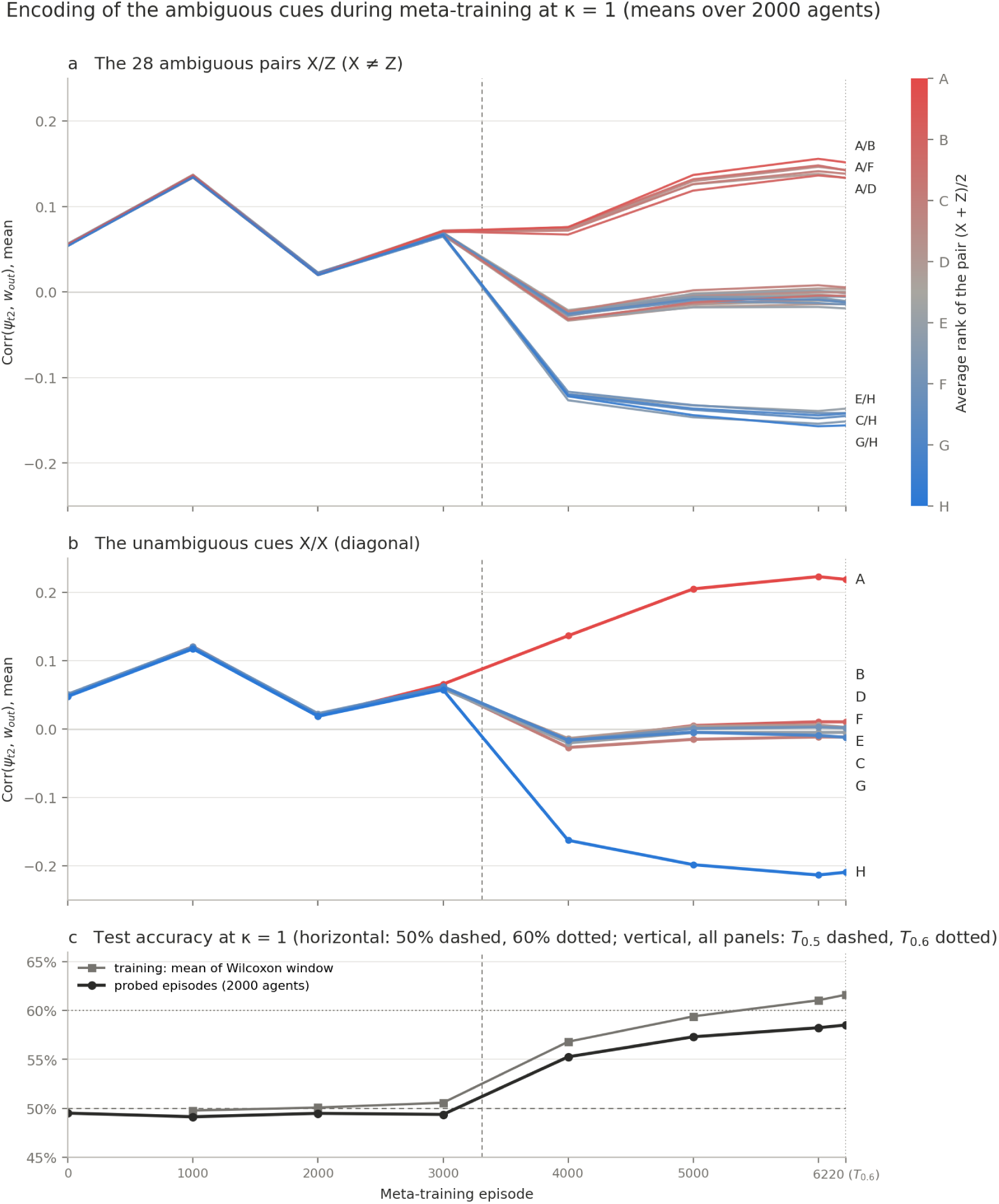
Encoding during meta-training at *κ* = 1, from the same probe and the same 2000 evaluation episodes as Figure 7 (one meta-training run). Each point is corr(*ψ_t_*_2_*, w*_out_) averaged over agents, at 0, 1000, …, 5000 episodes and at *T*_0.6_ (6220). (a) The 28 ambiguous pairs *X/Z*, coloured by the average rank of the pair; labels mark example pairs. Up to episode 3000 all pairs share one value. After that they split into pairs containing *A* (top), pairs containing *H* (bottom), and all others, which stay near zero. (b) The unambiguous items *X/X* (the diagonal). Only *A* and *H* move away from zero. (c) Test accuracy: mean of the Wilcoxon window during meta-training (grey, episodes with 4 to 8 items) and on the probed episodes (black, 8 items). Horizontal lines: 50% (dashed) and 60% (dotted). Vertical dashed line: *T*_0.5_. The last probe is at *T*_0.6_ (6220).

The final encoding is again additive: fitting *f* (*X*) + *f* (*Z*) on the 28 off-diagonal means gives *R*^2^ = 0.999 (largest residual 0.006), with *f* (*A*) = 0.14, *f* (*H*) = *−*0.14 and *|f| ≤* 0.01 for *B* to *G*. Moreover, fitting on one particular agent (agent 0) yields *R*^2^ = 0.997. Unlike MK’s network, whose *f* is graded, this network assigns a value only to the two end items. The diagonal agrees: *A* (0.22) and *H* (*−*0.21) reach about 75% of the additive prediction 2*f* (70% for MK’s network), while *B* to *G* lie within *±*0.01, so the middle items are not ordered even when shown unambiguously. Such a code is still effective. Comparing *f* (*x*) + *f* (*z*) with *f* (*y*) + *f* (*t*), with *f* (*A*) = *−f* (*H*) *>* 0, *f* = 0 elsewhere, and ties answered at random, gives 69.6% (computed exactly over all test-trial configurations), against the 75% ceiling. At *T*_0.6_, then, the network’s accuracy (58.5%) is not limited by the missing middle values. This analysis rests on a single meta-training run.

### 3.8 Linking two lists through an ambiguous item

In simple linking, where *D* and *E* are merged in both sub-lists, the network is near chance when it compares *D* with *E*, as expected (Figure 9). Of the other 27 pairs, 25 lie above the no-ambiguity baseline, for at least 10 of them with Wilson intervals that do not overlap; *AH* is at 100% in both, and *CD* is slightly below the baseline (72.9% against 74.8%, overlapping intervals; Table 7). The table and Figures 9 and 10 come from one rerun of all three evaluations with fixed seeds.

**Figure 9:**
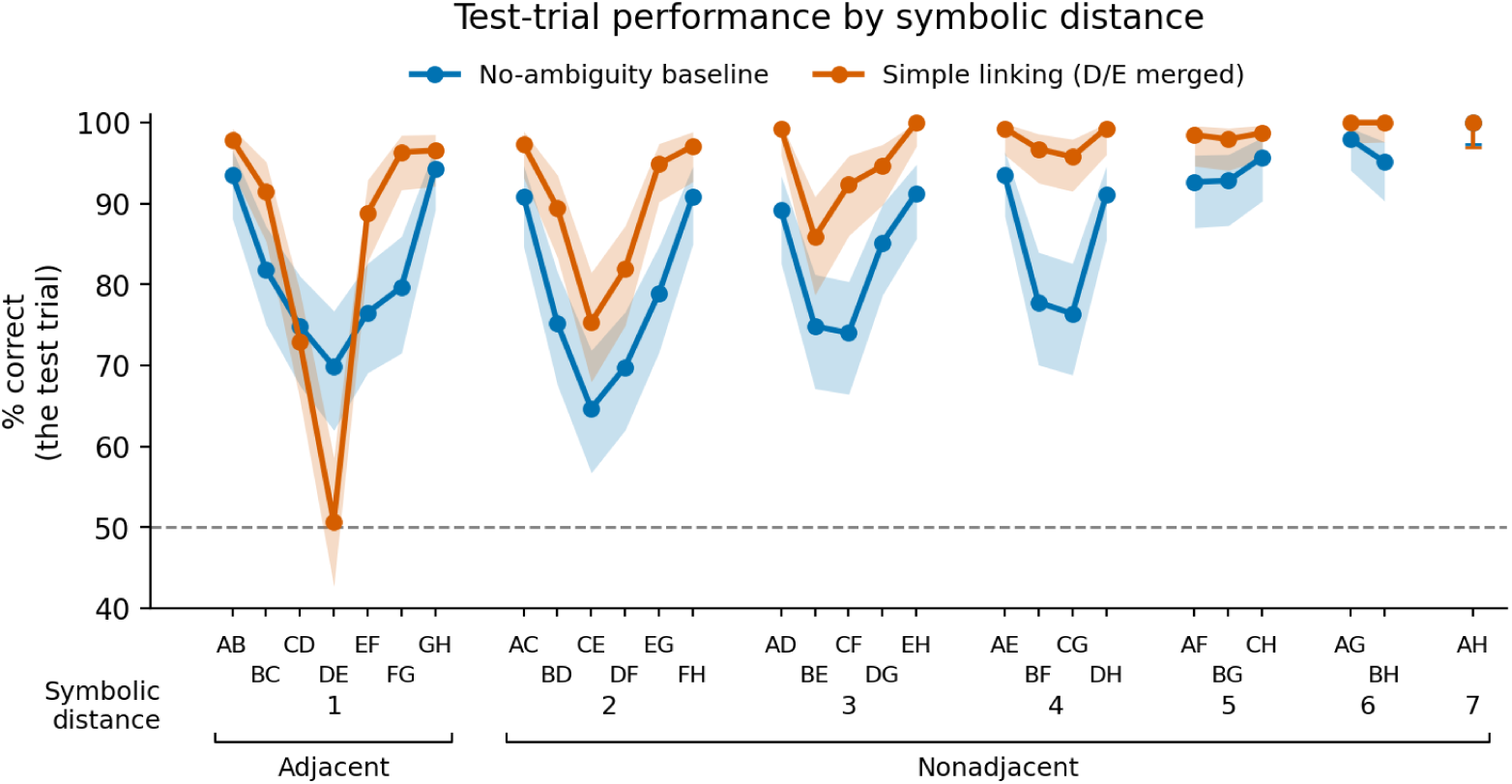
Simple linking (*D* and *E* merged) and the no-ambiguity baseline (MK’s standard evaluation with 20 training trials and a single test trial). Accuracy for each pair, with Wilson CIs.

**Figure 10:**
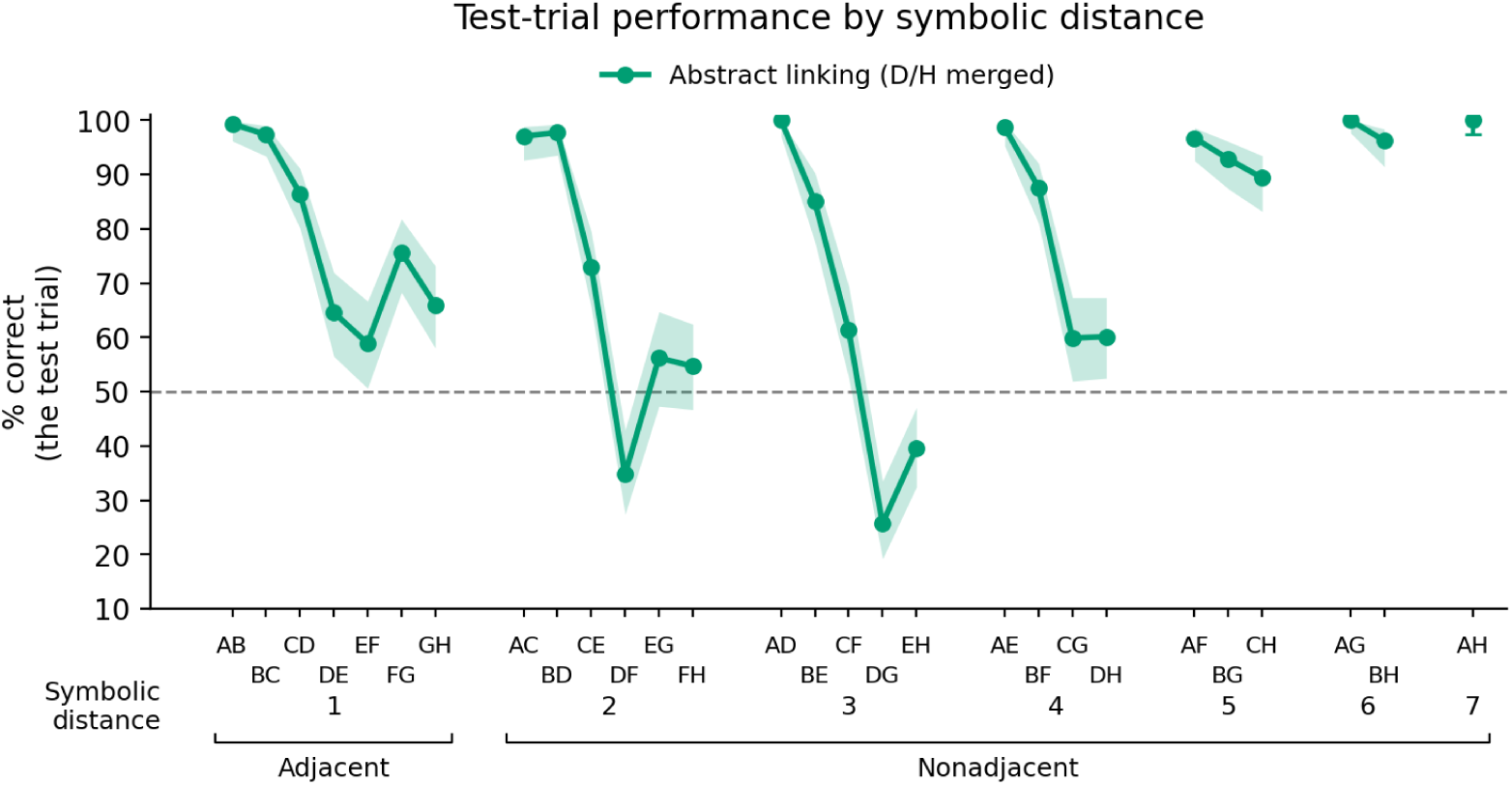
Abstract linking (*D* and *H* merged). Accuracy for each pair, with Wilson CIs.

**Table 7:** Per-pair accuracy (%) in the single test trial of the linking experiments and the no-ambiguity baseline, with 95% Wilson intervals; *n* is the number of test trials for the pair (4000 agents per condition, one test trial each, pair drawn uniformly at random). In abstract linking, the nine cross-list pairs (*AE*, *AF* , *AG*, *BE*, *BF* , *BG*, *CE*, *CF* , *CG*) together have 1085 correct trials out of 1287 (84.3%).

|  |  | Baseline |  | Simple linking |  | Abstract linking |  |
| Pair | Dist. | Acc. [CI] | *n* | Acc. [CI] | *n* | Acc. [CI] | *n* |
|---|---|---|---|---|---|---|---|
| *AB* | 1 | 93.5 [88.2, 96.6] | 139 | 97.8 [93.8, 99.3] | 139 | 99.3 [96.2, 99.9] | 144 |
| *BC* | 1 | 81.8 [75.0, 87.1] | 154 | 91.4 [85.3, 95.1] | 128 | 97.3 [93.3, 99.0] | 150 |
| *CD* | 1 | 74.8 [67.5, 81.0] | 155 | 72.9 [65.7, 79.1] | 166 | 86.5 [80.0, 91.1] | 148 |
| *DE* | 1 | 69.9 [62.0, 76.7] | 146 | 50.7 [42.7, 58.6] | 148 | 64.6 [56.5, 71.9] | 144 |
| *EF* | 1 | 76.5 [69.1, 82.6] | 149 | 88.8 [82.8, 92.9] | 152 | 58.9 [50.6, 66.6] | 141 |
| *FG* | 1 | 79.7 [71.5, 85.9] | 118 | 96.3 [91.7, 98.4] | 136 | 75.7 [68.3, 81.8] | 152 |
| *GH* | 1 | 94.3 [89.2, 97.1] | 141 | 96.5 [92.1, 98.5] | 144 | 66.0 [58.0, 73.2] | 147 |
| *AC* | 2 | 90.8 [84.7, 94.7] | 131 | 97.3 [93.2, 98.9] | 146 | 97.0 [92.6, 98.8] | 135 |
| *BD* | 2 | 75.2 [67.6, 81.5] | 145 | 89.4 [83.3, 93.5] | 142 | 97.7 [93.5, 99.2] | 132 |
| *CE* | 2 | 64.7 [56.7, 71.9] | 150 | 75.3 [68.0, 81.5] | 154 | 73.0 [65.5, 79.5] | 152 |
| *DF* | 2 | 69.8 [62.0, 76.6] | 149 | 81.9 [74.9, 87.2] | 149 | 34.8 [27.4, 42.9] | 141 |
| *EG* | 2 | 78.9 [71.6, 84.7] | 147 | 94.9 [90.2, 97.4] | 156 | 56.2 [47.3, 64.7] | 121 |
| *FH* | 2 | 90.8 [85.0, 94.6] | 142 | 97.1 [92.7, 98.9] | 136 | 54.7 [46.7, 62.4] | 150 |
| *AD* | 3 | 89.1 [82.6, 93.4] | 129 | 99.3 [96.0, 99.9] | 136 | 100.0 [97.0, 100.0] | 124 |
| *BE* | 3 | 74.8 [67.1, 81.2] | 143 | 85.8 [78.7, 90.8] | 127 | 85.0 [77.5, 90.3] | 120 |
| *CF* | 3 | 74.0 [66.4, 80.4] | 150 | 92.3 [86.0, 95.9] | 117 | 61.3 [52.5, 69.4] | 124 |
| *DG* | 3 | 85.2 [78.7, 89.9] | 155 | 94.7 [89.8, 97.3] | 150 | 25.7 [19.2, 33.5] | 140 |
| *EH* | 3 | 91.3 [85.6, 94.8] | 149 | 100.0 [97.1, 100.0] | 127 | 39.5 [32.4, 47.1] | 167 |
| *AE* | 4 | 93.5 [88.5, 96.4] | 154 | 99.3 [96.0, 99.9] | 138 | 98.7 [95.3, 99.6] | 150 |
| *BF* | 4 | 77.8 [70.1, 84.0] | 135 | 96.7 [92.5, 98.6] | 152 | 87.6 [81.0, 92.1] | 137 |
| *CG* | 4 | 76.4 [68.8, 82.6] | 144 | 95.8 [91.5, 97.9] | 165 | 59.9 [51.9, 67.3] | 152 |
| *DH* | 4 | 91.0 [85.5, 94.6] | 156 | 99.3 [96.0, 99.9] | 138 | 60.1 [52.5, 67.3] | 163 |
| *AF* | 5 | 92.6 [87.0, 96.0] | 136 | 98.5 [94.6, 99.6] | 131 | 96.7 [92.5, 98.6] | 152 |
| *BG* | 5 | 92.8 [87.3, 96.0] | 139 | 97.9 [94.1, 99.3] | 145 | 92.9 [87.4, 96.1] | 140 |
| *CH* | 5 | 95.7 [90.3, 98.1] | 116 | 98.7 [95.4, 99.6] | 153 | 89.4 [83.2, 93.4] | 141 |
| *AG* | 6 | 97.9 [94.1, 99.3] | 145 | 100.0 [97.4, 100.0] | 146 | 100.0 [97.7, 100.0] | 160 |
| *BH* | 6 | 95.1 [90.3, 97.6] | 144 | 100.0 [97.6, 100.0] | 155 | 96.2 [91.4, 98.4] | 132 |
| *AH* | 7 | 100.0 [97.3, 100.0] | 139 | 100.0 [97.0, 100.0] | 124 | 100.0 [97.3, 100.0] | 141 |

We think the upward shift arises because merging *D* and *E* leaves seven distinguishable items instead of eight, so the 20 training trials cover fewer adjacent pairs; we have not tested this. A baseline with seven items would test it.

In abstract linking, where *D* and *H* are merged, the junction between the sub-lists is ambiguous (Figure 10). Across sub-lists, the nine pairs of *A*, *B* or *C* with *E*, *F* or *G* are answered correctly in 1085 of 1287 trials (84.3%; for each pair we multiplied the accuracy in Table 7 by its *n* to get the number of correct trials, then summed over the nine pairs). Accuracy falls from *A* to *C*, the item closest to the junction: *AE*, *AF* and *AG* are above 90%, the pairs of *B* with *E*, *F* and *G* are between 85% and 93%, *CE* is near 70%, and *CF* and *CG* are near 60%. Within the first sub-list the results show nothing unusual. The second sub-list was learned poorly. Its pairs without *D* or *H* (*EF* , *EG*, *FG*) are much less accurate than the corresponding pairs of the first sub-list, some close to chance. The pairs involving *D* and *H* show a pattern we cannot yet interpret: *DE* is better than *EH*, while *DF* and *DG* are much lower than *FH* and *GH*. *DF* , *DG* and *EH* are below chance, with intervals that exclude 50%, so on these pairs the network is wrong more often than right.

These results do not yet show that the two lists are linked. We did not run a control in which the sub-lists share no item, and items of the first sub-list may be ranked above those of the second through the values learned within each sub-list alone. They also come from MK’s network only, with no replicate networks, and we regard them as preliminary.

## 4 Discussion

We asked what a meta-learned plastic network does in transitive inference when it cannot always identify the items. Our results provide evidence that MK’s network (Miconi and Kay, 2025), meta-trained without any ambiguity, stays accurate when the ambiguity leaves the answer determined, whether the ambiguity is in a test item or was present during learning. The networks meta-trained with uncertain learning do the same. Our results suggest that at full ambiguity MK’s network reads out an ambiguous item as roughly the sum of two learned item values, and comparing such sums reaches the 75% ceiling once the values are ordered. Networks meta-trained at full ambiguity learned more slowly, and networks meta-trained with ambiguity did not, at our budgets, do better than MK’s network. On trials whose answer is undetermined every agent scores 50% on average, so near-chance accuracy there confirms the task design and says nothing about reasoning.

At full ambiguity, MK’s network keeps the decision axis and the reward-signed neuromodulation that MK describe. The additivity needs no training on ambiguous items: the ambiguous stimulus is the average of its two items, and the network never saw one during meta-training, so the additive form comes from the input. What the network learns within an episode is the value of each item. The resulting rule, comparing *f* (*x*) + *f* (*z*) with *f* (*y*) + *f* (*t*), is optimal at *κ* = 1 for any increasing *f*; this is a derivation and holds exactly. That the network implements it is supported by the additive fit to the single-slot readout (*R*^2^ = 0.998 on means over agents) and by the anticorrelated slot weights. That the two slots combine by subtraction is an inference.

Meta-training with ambiguity did not produce better networks than MK’s. At *κ* = 1, the five networks meta-trained there are below MK’s network, below a Bayesian agent that does not use adjacency, and far below one that does. Meta-trained agents have been argued to approach Bayes-optimal behaviour on the task distribution they were trained on (Mikulik et al., 2020), so this shortfall needs an explanation, and training budget is a candidate. The seeds stopped as soon as they were significantly above 60%, after 5140 to 7390 episodes. The single network trained for 50 000 episodes, longer than MK’s network (30 000), was better than all five, and its overall CI overlaps that of MK’s network in the same evaluation run, although it is still below on easy trials (Table 6). Even at *κ* = 0 the seeds trained for 20 000 episodes are below MK’s network, so budget and stopping rule are confounded with ambiguity, and we have not tested longer meta-training. The network meta-trained at *κ* = 1 whose encoding we followed assigned values only to the end items. That code allows 69.6%, well above the 58.5% the network reached at *T*_0.6_, so the code was not what limited it.

Our results provide evidence that full ambiguity slows meta-training. Every seed at *κ* = 1 needed more episodes to reach *T*_0.6_ than every seed at *κ* = 0, *κ* = 0.5 or under uncertain learning. Beyond that contrast the data do not support a finer dose-response claim, because the seed-to-seed s.d. of *T*_0.6_ (400–900 episodes) is as large as most differences between neighbouring *κ* in single runs.

In abstract linking, the only connection between the sub-lists is an item that sometimes stands for the bottom of one list and sometimes for the top of the other. The network ranks items of the first list above those of the second, correctly in 84.3% of trials on the nine cross-list pairs, with pair accuracies from above 90% down to near 60% and the highest values for *A*. This is preliminary, and it does not show that the lists are linked, because there is no control in which the sub-lists share no item. It does set up a direct test of whether a plastic network can link separately learned lists through an item it cannot identify. The second sub-list was learned poorly, some pairs with the merged items are below chance, and the results come from MK’s network alone.

This work makes three contributions. First, it offers a way to study transitive inference when items cannot be identified: a structured code in which any two items can be made exactly indistinguishable, test trials whose answer is determined or undetermined by construction, and two reference agents, a ceiling and a Bayesian observer, that show what is achievable. Second, it provides evidence that a plastic network meta-trained only on identifiable items still answers correctly when ambiguity leaves the answer determined, and that networks can be meta-trained when no item is ever seen unambiguously, at the cost of slower learning. Third, it suggests how the network reads out an ambiguous item: as the sum of two learned item values, a consequence of the averaged input, and comparing such sums is optimal at full ambiguity. This gives a specific, testable account of how a learner that builds orderings from experience can cope with inputs that do not identify the underlying item.

### Limitations

All ambiguity experiments use one construction, the structured averaging code. With another way of making items ambiguous, for example noise rather than averaging, the readout need not be additive, and we have not tested any. The additive readout was measured only in MK’s network and in one network trained at *κ* = 1, and fitted to means over agents and, for MK’s network, to one single agent. We have not measured whether the network guesses on undetermined trials, as an ideal reasoner would, or answers confidently and is right half the time; the below-chance pairs in abstract linking suggest it can be confidently wrong. The network’s responses are stochastic, and we have not separated the contributions of response noise and imperfect value learning to the gap below the ceiling. Because agents keep learning during test trials, impossible trials are counted only in the first test trial, which leaves few of them; freezing the Hebbian updates at test would remove this restriction. Only *κ* = 0, 0.5 and 1 and uncertain learning have five seeds. The other rates were run once, so the exception at *κ* = 0.95 needs replication, and the earlier rise of the learning curves at *κ* = 1 and intermediate rates is unexplained. *T*_0.5_ is unreliable as an onset of learning (6 of 20 runs returned to chance after it). Why non-blocking accuracy exceeds the no-ambiguity accuracy, and whether the dropout-trained networks converged to MK’s passive solution, are open. We have not checked whether the seeds converged to the passive solution either. Distance effects under ambiguity, and random ambiguity restricted to training or to test trials, remain to be tested.

## Conclusion

Our results provide evidence that a plastic network meta-trained on identifiable items still answers correctly when ambiguity leaves the answer determined, and they show that networks can be meta-trained when every item is ambiguous, although learning is slower. They suggest that the network reads out an ambiguous item as the sum of two learned item values, a rule that reaches the ceiling once the values are ordered. Whether ambiguity limits what meta-training can reach is open, because training budget is confounded with it, and so is whether separately learned lists can be linked through an item the network cannot identify. Separating budget from ambiguity and adding a no-link control are the next steps. Because the task, the structured code and the reference agents are specified in full, they can be used to test other models of TI under ambiguity.

## Code and data availability

Code for the original MK model of (Miconi and Kay, 2025) is available at https://github.com/ThomasMiconi/TransitiveInference. Our modified code, the per-seed outputs and the evaluation logs will be made available in a public repository.

## Author contributions

Conceptualization and methodology: S.F.F. and V.G. Software, simulations and analysis: V.G. Supervision: S.F.F. Writing: S.F.F., with review and editing by both authors. Both authors approved the final version.

## Use of AI tools

The authors drafted this manuscript in collaboration with Claude Opus 5.5 (Anthropic), used through Claude Code. Claude drafted text from the authors’ internal working documents and outlines, and the authors wrote other parts by hand and edited the whole. Claude also checked the references against the DOI registry and ran simulated peer reviews, whose suggestions the authors accepted or rejected. It helped with part of the analysis: V.G. used it to fit the additive model *f* (*X*) + *f* (*Z*) and to compute *R*^2^, and as an aide for spotting code bugs. It ran no meta-training or evaluation runs, and all other analysis was performed by V.G. The authors reviewed every claim, number and citation, and take full responsibility for the content.

## Footnotes

1 https://github.com/ThomasMiconi/TransitiveInference

## References

Shawn Beaulieu, Lapo Frati, Thomas Miconi, Joel Lehman, Kenneth O. Stanley, Jeff Clune, and Nick Cheney. Learning to continually learn. In ECAI 2020, Frontiers in Artificial Intelligence and Applications. IOS Press, 2020. URL 10.3233/faia200193.

Timothy E. J. Behrens, Timothy H. Muller, James C. R. Whittington, Shirley Mark, Alon B. Baram, Kimberly L. Stachenfeld, and Zeb Kurth-Nelson. What is a cognitive map? organizing knowledge for flexible behavior. Neuron, 100(2):490–509, October 2018. URL 10.1016/j.neuron.2018.10.002.

P. E. Bryant and T. Trabasso. Transitive inferences and memory in young children. Nature, 232(5311):456–458, August 1971. URL 10.1038/232456a0.

Simon Ciranka, Juan Linde-Domingo, Ivan Padezhki, Clara Wicharz, Charley M. Wu, and Bernhard Spitzer. Asymmetric reinforcement learning facilitates human inference of transitive relations. Nature Human Behaviour, 6(4):555–564, January 2022. URL 10.1038/s41562-021-01263-w.

Kenji Doya. Metalearning and neuromodulation. Neural Networks, 15(4–6):495–506, June 2002. URL 10.1016/s0893-6080(02)00044-8.

Jeffery A. Dusek and Howard Eichenbaum. The hippocampus and memory for orderly stimulus relations. Proceedings of the National Academy of Sciences, 94(13):7109–7114, June 1997. URL 10.1073/pnas.94.13.7109.

B. Efron. Bootstrap methods: Another look at the jackknife. The Annals of Statistics, 7(1): 1–26, January 1979. URL 10.1214/aos/1176344552.

Bradley Efron. Better bootstrap confidence intervals. Journal of the American Statistical Association, 82(397):171–185, March 1987. URL 10.1080/01621459.1987.10478410.

Chelsea Finn, Pieter Abbeel, and Sergey Levine. Model-agnostic meta-learning for fast adaptation of deep networks, 2017. URL 10.48550/ARXIV.1703.03400. Proceedings of the 34th International Conference on Machine Learning (ICML 2017), PMLR 70:1126–1135. https://proceedings.mlr.press/v70/finn17a.html.

Michael J. Frank, Jerry W. Rudy, and Randall C. O’Reilly. Transitivity, flexibility, conjunctive representations, and the hippocampus. ii. a computational analysis. Hippocampus, 13(3): 341–354, January 2003. URL 10.1002/hipo.10084.

Mona M. Garvert, Raymond J. Dolan, and Timothy E. J. Behrens. A map of abstract relational knowledge in the human hippocampal–entorhinal cortex. eLife, 6, April 2017. URL 10.7554/elife.17086.

Wulfram Gerstner, Marco Lehmann, Vasiliki Liakoni, Dane Corneil, and Johanni Brea. Eligibility traces and plasticity on behavioral time scales: Experimental support of neo-hebbian three-factor learning rules. Frontiers in Neural Circuits, 12, July 2018. URL 10.3389/fncir.2018.00053.

Greg Jensen, Fabian Muñoz, Yelda Alkan, Vincent P. Ferrera, and Herbert S. Terrace. Implicit value updating explains transitive inference performance: The betasort model. PLOS Computational Biology, 11(9):e1004523, September 2015. URL 10.1371/journal.pcbi.1004523.

Leslie Pack Kaelbling, Michael L. Littman, and Anthony R. Cassandra. Planning and acting in partially observable stochastic domains. Artificial Intelligence, 101(1–2):99–134, May 1998. URL 10.1016/s0004-3702(98)00023-x.

Kenneth Kay, Natalie Biderman, Ramin Khajeh, Manuel Beiran, Christopher J. Cueva, Daphna Shohamy, Greg Jensen, Xue-Xin Wei, Vincent P. Ferrera, and L. F. Abbott. Emergent neural dynamics and geometry for generalization in a transitive inference task. PLOS Computational Biology, 20(4):e1011954, April 2024. URL 10.1371/journal.pcbi.1011954.

Diederik P. Kingma and Jimmy Ba. Adam: A method for stochastic optimization, 2014. URL 10.48550/ARXIV.1412.6980.

Dharshan Kumaran and James L. McClelland. Generalization through the recurrent interaction of episodic memories: A model of the hippocampal system. Psychological Review, 119(3):573– 616, July 2012. URL 10.1037/a0028681.

Samuel Lippl, Kenneth Kay, Greg Jensen, Vincent P. Ferrera, and L. F. Abbott. A mathematical theory of relational generalization in transitive inference. Proceedings of the National Academy of Sciences, 121(28), July 2024. URL 10.1073/pnas.2314511121.

Wei Ji Ma, Jeffrey M. Beck, Peter E. Latham, and Alexandre Pouget. Bayesian inference with probabilistic population codes. Nature Neuroscience, 9(11):1432–1438, October 2006. URL 10.1038/nn1790.

Francesco Mannella and Giovanni Pezzulo. Transitive inference as probabilistic preference learning. Psychonomic Bulletin & Review, 32(2):674–689, October 2024. URL 10.3758/s13423-024-02600-6.

Thomas Miconi and Kenneth Kay. Neural mechanisms of relational learning and fast knowledge reassembly in plastic neural networks. Nature Neuroscience, 28(2):406–414, January 2025. URL 10.1038/s41593-024-01852-8.

Thomas Miconi, Jeff Clune, and Kenneth O. Stanley. Differentiable plasticity: training plastic neural networks with backpropagation, 2018. URL 10.48550/ARXIV.1804.02464. Proceedings of the 35th International Conference on Machine Learning (ICML 2018), PMLR 80.

Thomas Miconi, Aditya Rawal, Jeff Clune, and Kenneth O. Stanley. Backpropamine: training self-modifying neural networks with differentiable neuromodulated plasticity, 2020. URL 10.48550/ARXIV.2002.10585. 7th International Conference on Learning Representations (ICLR 2019).

Vladimir Mikulik, Grégoire Delétang, Tom McGrath, Tim Genewein, Miljan Martic, Shane Legg, and Pedro A. Ortega. Meta-trained agents implement bayes-optimal agents, 2020. URL 10.48550/ARXIV.2010.11223. Advances in Neural Information Processing Systems 33 (NeurIPS 2020).

Volodymyr Mnih, Adrià Puigdomènech Badia, Mehdi Mirza, Alex Graves, Timothy P. Lillicrap, Tim Harley, David Silver, and Koray Kavukcuoglu. Asynchronous methods for deep reinforcement learning, 2016. URL 10.48550/ARXIV.1602.01783.

Stephanie Nelli, Lukas Braun, Tsvetomira Dumbalska, Andrew Saxe, and Christopher Summerfield. Neural knowledge assembly in humans and neural networks. Neuron, 111(9):1504– 1516.e9, May 2023. URL 10.1016/j.neuron.2023.02.014.

Alexandre Pouget, Jeffrey M. Beck, Wei Ji Ma, and Peter E. Latham. Probabilistic brains: knowns and unknowns. Nature Neuroscience, 16(9):1170–1178, August 2013. URL 10.1038/nn.3495.

Jürgen Schmidhuber. Learning to control fast-weight memories: An alternative to dynamic recurrent networks. Neural Computation, 4(1):131–139, January 1992. URL 10.1162/neco.1992.4.1.131.

Joshua B. Tenenbaum, Charles Kemp, Thomas L. Griffiths, and Noah D. Goodman. How to grow a mind: Statistics, structure, and abstraction. Science, 331(6022):1279–1285, March 2011. URL 10.1126/science.1192788.

F. Robert Treichler and Debra Van Tilburg. Concurrent conditional discrimination tests of transitive inference by macaque monkeys: List linking. Journal of Experimental Psychology: Animal Behavior Processes, 22(1):105–117, 1996. URL 10.1037/0097-7403.22.1.105.

Jane X. Wang, Zeb Kurth-Nelson, Dharshan Kumaran, Dhruva Tirumala, Hubert Soyer, Joel Z. Leibo, Demis Hassabis, and Matthew Botvinick. Prefrontal cortex as a meta-reinforcement learning system. Nature Neuroscience, 21(6):860–868, May 2018. URL 10.1038/s41593-018-0147-8.

Steven D. Whitehead and Dana H. Ballard. Learning to perceive and act by trial and error. Machine Learning, 7(1):45–83, July 1991. URL 10.1007/bf00058926.

James C. R. Whittington, Timothy H. Muller, Shirley Mark, Guifen Chen, Caswell Barry, Neil Burgess, and Timothy E. J. Behrens. The tolman-eichenbaum machine: Unifying space and relational memory through generalization in the hippocampal formation. Cell, 183(5): 1249–1263.e23, November 2020. URL 10.1016/j.cell.2020.10.024.

Frank Wilcoxon. Individual comparisons by ranking methods. Biometrics Bulletin, 1(6):80, December 1945. URL 10.2307/3001968.

Edwin B. Wilson. Probable inference, the law of succession, and statistical inference. Journal of the American Statistical Association, 22(158):209–212, June 1927. URL 10.1080/01621459.1927.10502953.

Dagmar Zeithamova, April L. Dominick, and Alison R. Preston. Hippocampal and ventral medial prefrontal activation during retrieval-mediated learning supports novel inference. Neuron, 75(1):168–179, July 2012. URL 10.1016/j.neuron.2012.05.010.

